# Erv14 and Svp26 regulate extracellular secreted protein and COPII networks by proximity labeling in *Aspergillus niger*

**DOI:** 10.64898/2026.12.18.775138

**Authors:** Futi Bi, Junwei Zheng, Yuzhu Ye, Bin Wang, Li Pan

## Abstract

The filamentous fungus *Aspergillus niger* is a cornerstone of protein production, yet the mechanistic basis of its exceptional protein secretion capacity remains incompletely understood, hindering rational strain improvement. Here, we systematically dissect the COPII vesicle trafficking machinery, focusing on both the nine cargo receptors and the core regulatory components SarA and Sec24. Using multiple approaches, including gene deletion, CRISPRi transcriptional repression and TurboID-based proximity labeling proteomics (newly established in *A. niger*), we systematically uncover the functional landscape of the machinery. Phenotypic screening reveals that five cargo receptors, Erp1, Erp2, Erv14, Svp26 and Emp47, are critical for growth, stress tolerance, and secretion, with Erv14 and Svp26 specifically required for efficient glucoamylase export. Meanwhile, CRISPRi-mediated repression of SarA and Sec24 severely impairs growth and extracellular enzyme production. Integrative transcriptomic and proximity proteomics analyses assign distinct receptor functions: Erp1 links to mitochondrial proteins, Erv14 to membrane protein trafficking, and Svp26 to carbon-source transport. Strikingly, we find that Erp1 and Svp26 preferentially interact with Sec23 over Sec24, revealing an unexpected cargo-receptor interface that diverges from the canonical Sec24-centric adaptor model. Moreover, the secreted protein glucoamylase trafficking depends on ER quality control factors (PdiA, KarA) and Ssp120. Collectively, these findings establish mechanistic nodes for engineering high-efficiency protein secretion in filamentous fungi.

## 1. Introduction

As a Generally Recognized as Safe (GRAS) organism (Garrigues et al., 2021), *Aspergillus niger* is widely used in food and chemical industries for enzymes and organic acids production (Cairns et al., 2021). Whiles its homologous proteins can reach up to 30 g/L, the yields of many heterologous proteins often results in unexpected low yields, severely limiting its industrial application (Li et al., 2020; Li et al., 2023). Overcoming this shortage requires a deeper understanding of the molecular machinery governing protein secretion in *A. niger*.

The endoplasmic reticulum (ER) to the Golgi apparatus mediated by COPII (coat protein complex II) vesicles, constitutes the rate-limiting step of the secretory pathway (Dancourt and Barlowe, 2010; Bisnett et al., 2021). While the core COPII coat components (Sar1, Sec23/24, Sec13/31) are highly conserved and essential for vesicle budding (Béthune and Wieland, 2018; Downes and Zanetti, 2025; Flood et al., 2025), the selective packaging of diverse secretory cargos relies primarily on a suite of cargo receptors embedded in the COPII machinery. In *Saccharomyces cerevisiae*, nine such cargo receptors have been identified, classified into three families, namely the P24 family (Erp1, Erp2, Erv25 and Emp24), the ERV family (Erv14, Svp26 and Erv29), and the ERGIC53 family (Vip36 and Emp47). These receptors undertake distinct trafficking tasks and are presumed to be core determinants of the high-level secretion capacity in fungi (Bue and Barlowe, 2009; Fujita et al., 2011; Herzig et al., 2012; Rodriguez-Gallardo et al., 2020; Ronzier and Satpute-Krishnan, 2025). Nevertheless, their physiological functions and cargo specificity remain largely uncharacterized in *A. niger*. Although our previous work showed that the deletion or overexpression of *erv14* profoundly affects fungal growth and protein secretion (Zheng et al., 2023), and studies in *Trichoderma reesei* suggested that P24/Erv29 knockouts reduce cellulases production (Wang et al., 2025b). Overall, the detailed biological functions of these receptor families have not been systematically elucidated in *A. niger* to date.

To address this gap, we combined phenotypic screening with TurboID-based proximity labeling, a high-throughput method that captures protein-protein interactions with in approximately 10 nm in living cell (Branon et al., 2018; P et al., 2020; Li and Farías, 2026), to dissect the functional networks of those cargo receptors. The approach has been widely used to study protein-protein interactions in living cells, plants, fungi, and other organisms (Hollstein et al., 2022; Melkonian et al., 2022; Georgiou et al., 2023; Jiang et al., 2024).

In this study, we investigated COPII vesicle assembly and the biological functions of nine COPII cargo receptors, as well as their roles in regulating protein secretion in *A. niger*. We constructed transcriptional repression strains for core COPII components (SarA, Sec12, Sec24) to compare their growth and protein secretion. We also introduced proximity labeling techniques to analysis the interaction of SarA and Sec24. Furthermore, by integrating TurboID proteomics with transcriptomics analysis, we systematically analysis the function of three key receptors, Erp1, Erv14, and Svp26. Glucoamylase was used as a model secreted protein to reveal the critical regulatory nodes linking COPII receptor function to efficient enzyme export. Our findings demonstrate that COPII and the cargo receptors play vital roles differentially, providing novel insights into the cargo-receptor logic that underpins the superior secretory capacity of *A. niger*.

## 2. Materials and Methods

### 2.1. Strains, reagents and cultural conditions

The strains utilized and engineered in this study were listed in supplemental Table S1. *Escherichia coli* Mach1 T1 was used for plasmid construction and cultivated in Luria–Bertani (LB) broth at 37°C. *A. niger* CBS513.88 Δ*kusA*Δ*pyrG* was used as the host for gene manipulation. *A. niger* CBS513.88 or *A. niger* CBS513.88 Δ*kusA* was used as the control strain. *A. niger* COPII vesicle cargo deficient strains were from previous report (Zheng et al., 2023). For mycelium harvest, 2×10^4^ spores/mL were inoculated in DPY medium (2% glucose, 1% peptone, 0.5 % yeast extract, 0.5 % KH_2_PO_4_, 0.05 % MgSO_4_·7H_2_O, pH 5.5) at 30°C for 48 hours. Fresh spores were obtained on PDA plate at 30°C for 5 days. All reagents used were commercially available at analytical grade or above.

PrimeSTAR® Max DNA Polymerase (Code No. R045A) and In-Fusion® Snap Assembly Master Mix (Code No. 638947) were purchased from TaKaRa Biotechnology (Dalian) Co., Ltd. Pierce™ Streptavidin-coated magnetic beads (Code No. 88817) and Zeba™ Desalting Spin Columns (Code No. 89893) were purchased from Thermo Fisher Scientific. Primers synthesized in the study and the sequencing services were provided by Tianyi Huiyuan Biotechnology Co., Ltd. Biotinylated proteins enriched in this study were identified by LC/MS at Sangon Biotech (Shanghai) Co., Ltd Wuhan Branch. The proximity labeling proteome data are provided in Data S2.

### 2.2. Plates culturation and fermentation

For phenotypic analysis of deficient and CRISPRi strains, CD medium (2 % glucose, 0.3% NaNO_3_, 0.2 % KCl, 0.1% KH_2_PO_4_, 0.05 % MgSO_4_·7H_2_O, 0.001 % FeSO_2_·7H_2_O) was used; glucose was replaced equimolarly with dextrin, sucrose, fructose or glycerol when indicated. Stress assays were performed on PDA plates supplemented with corresponding reagents. Media were sterilized at 115 °C for 20 min.

Fresh spores (1×10^8^ spores/mL) were spot-inoculated onto 60 mm plates (5 mL medium/plate; ≥2 biological replicates) and incubated at 30°C. Colony diameters were measured after 5 days on skim milk or PDA plates, and after 12 days on CD plates with different carbon sources.

For fermentation, spores (2×10^4^/mL) were inoculated into 250 mL flasks containing 50 mL DPY medium and cultured at 30°C, 220 rpm for 9 days. Glucoamylase activity, pH and protein secretion were monitored, and glucoamylase activity was determined as previously described (Zhu et al., 2017). Mycelia of Δ*erp1* (1), Δ*erp2* (2), Δ*erv14* (14), Δ*svp26* (26), and Δ*emp47* (47) from day 3 were collected for RNA-seq (Sangon Biotech) with *A. niger* CBS513.88 Δ*kusA* (W) as control. The RNA-seq data are provided in Data S1.

### 2.3. Fluorescence observation

Spores were inoculated onto sterile 18 mm coverslips placed in 60 mm dishes containing 0.4 mL DPY medium (with or without 20 μg/mL BFA). After static incubation at 30°C. for 10–16 h, coverslips were inverted onto glass slides. Fluorescence was observed using a Zeiss microscope (40× objective; GFP exposure 2000 ms, bright-field 200 ms) (Bi et al., 2026).

### 2.4. Plasmids and strains construction

All plasmids were constructed using In-Fusion® Snap Assembly. For GlaA-meGFP expression in cargo-deficient strains, GlaA cDNA was fused to meGFP and integrated at the An03g06820/An03g06830 locus. Besides, the Sec24-meGFP with P*tef* promoter was integrated at *pyrG* locus with *pyrG* marker. For CRISPRi strains targeting *sarA, sec12, sec24*, dCas9-Mxi was amplified from previous reports (Yu et al., 2022), with VirD2-NLS at the N-terminus (Le et al., 2025) and Strep II-FLAG at the C-terminus. Transcription start site was based on transcriptome in this research. sgRNA was selected and optimized between −50 bp and +50 bp of the TSS (Doench et al., 2014). TSS sgRNA was shown in supplemental Table S2.

For proximity labeling, the TurboID gene (codon-optimized for *A. niger*) and 3× Flag was cloned into vector 3MH digested with *Nco* I/*Pac* I, together with the Pna/TPI promoter and T*amyA* terminator, generating plasmid p10 (Li et al., 2023). Integration of p10 was performed at the *amyA* locus. For SarA-TurboID and expression, *sarA* cDNA was amplified from *A. niger* cDNA and fused to *TurboID*-*Ttef*; the fusion was inserted into *pyrG* or pFC330 backbones (*Nco* I/*Eco32* I digestion) to yield p20p (*pyrG* locus integration) and p20a (autonomously replicating) (Katayama et al., 2019; Zheng et al., 2023). A Strep II tag was used for enrichment and a FLAG tag for detection (Wang et al., 2025a). For Sec24, Erp1, Erv14, Svp26, GlaA_1-514_ and GlaA_1-514_-HDEL, Their TurboID fusion constructs driven by the P*tef* promoter were integrated into the *pyrG* locus. To reduce non-specific enrichment, TurboID-tagged cargo receptors were introduced into corresponding cargo receptor-deficient strains to reduce non-specific enrichment.

Protoplast transformation followed standard protocols using >40 μg plasmid DNA and the *pyrG* auxotrophic marker. More than 40 μg plasmid DNA was used to transform protoplasts. A high osmotic pressure Czapek–Dox (HCD) medium, containing sucrose at a concentration of 1 M, was used for the transformation of protoplasts (Li et al., 2021; Zheng et al., 2023). Except for GlaA-meGFP transformation in cargo deficient strain with the *PtrA* marker (Sun et al., 2019) and receptors-TurboID with the *hph* marker, the uridine auxotrophic marker *pyrG* from *A. nidulans* (AN*pyrG*) served as the selection marker for recombinants (Huang et al., 2021; Chen et al., 2024; Yao et al., 2025). Recombinants were verified by PCR. Plasmids and detailed primers information are provided in Supplemental Tables S3 and S4.

### 2.5. Biotinylation and enrichment of biotinylated proteins

Fresh spores were cultured in CDYN (CD with 0.17% YNB-biotin (Coolabar, Code No. PM2069-Biotin)) medium for sufficient mycelium (Initial SarA proximity labeling in DPY medium (2 days) showed high non-specific background. All subsequent labeling experiments were therefore performed in CDYN medium to improve specificity). Biotin (0.5 mM final), ATPNa_2_ (1 mM) and MgCl_2_ (5 mM) were added and incubation continued for 6 h. Mycelia were collected, washed with ice-cold water, ground under liquid nitrogen, and lysed in RIPA buffer (P0013B, Beyotime). After centrifugation (12,000×g, 15 min, 4 °C), free biotin was removed using Zeba desalting columns. Desalted protein was incubated with 50 μL pre-activated streptavidin magnetic beads for 2 h at room temperature with gentle rotation. Beads were washed sequentially with RIPA buffer, 1 M KCl, 0.1 M Na_2_CO_3_ (pre-chilled), 2 M urea in 10 mM Tris-HCl (pH 8.0), and twice with RIPA buffer. Biotinylated proteins were eluted by incubating beads with 4× SDS loading buffer (containing 2 mM biotin and 20 mM DTT) at 95 °C for 10 min (Branon et al., 2018; Zhou et al., 2023). For Strep II-tagged SarA/Sec24/GlaA-TurboID, enrichment was performed similarly using Strep II agarose beads, followed by elution.

### 2.6. Optimization of proximity labeling

To determine optimal biotin incubation time, mycelia were harvested at 10 min, 1 h, 6 h and 24 h after biotin addition, and biotinylation levels were compared by western blot. Different streptavidin beads (88817, 65202, Thermo Fisher; P2151, Beyotime; HY-K0208, MedChemExpress) were benchmarked using 5 μg biotinylated protein L (RPL-P814R, ACROBiosystems). For free biotin removal, 4 methods were compared: desalting columns, methanol precipitation, dialysis and ultrafiltration (3500 Da centrifugal filter, 4 °C, three buffer exchanges). The most efficient method (desalting columns) was adopted (Melkonian et al., 2022).

### 2.7. Western blot

Samples were separated on 12% SDS-PAGE gels (60 V for 30 min, then 120 V for 60–90 min) and transferred to PVDF membranes (150 mA, 1.5 h). Membranes were blocked with 5% non-fat milk for 2 h, incubated with primary antibody (anti-FLAG, D6W5B, CST, 1:2000) for 2 h, then with HRP-conjugated secondary antibody (AS014, ABclonal, 1:5000) for 1.5 h. HRP-conjugated streptavidin (434323, Thermo Fisher, 1:2500) was used to detect biotinylated proteins. Signal was developed using BeyoECL (P0018, Beyotime).

### 2.8. LC-MS/MS sample preparation and data acquisition

Beads were resuspended in 2.5% SDS, 100 mM Tris-HCl (pH 8.5) and heated at 95 °C for 10 min. Proteins were precipitated with TCA, redissolved in 1% SDC, 100 mM Tris-HCl (pH 8.5), 10 mM TCEP, 40 mM CAA, and incubated at 60 °C for 30 min. The sample was diluted 1:1 with water and digested with trypsin (1:50 enzyme protein) at 37 °C overnight. Peptides were analyzed on an UltiMate 3000 RSLCnano system coupled to a Q Exactive HF mass spectrometer. Raw data were searched with MaxQuant (v1.6.6.0) against the *Aspergillus niger* CBS513.88 proteome (UniProt) (Ahmad et al., 2025).

### 2.9. Data analysis

Protein interaction networks were retrieved from STRING (Szklarczyk et al., 2023) and visualized with Cytoscape (CytoHubba clustering). Subcellular localization was predicted with Deep Loc (Odum et al., 2024), GO annotation with DAVID (Sherman et al., 2022). Volcano plots were generated using an online tool (hiplot.com.cn). Significant differences between sample groups were assessed by one-way ANOVA using Excel. Statistical significance: ns p>0.05, *p <0.05, **p <0.01, and ***p <0.001.

## 3. Results

### 3.1. Cargo receptors Erv14, Svp26 regulate protein secretion in *A. niger*

To explore the biological functions of COPII vesicle cargo receptors in *A. niger*, nine cargo receptor deletion strains were constructed and subjected to phenotypic analysis under various stress and culture conditions. As shown in Fig. 1A and Fig. 1B, all deletion strains were spotted on different solid media to observe their vegetative growth characteristics compared with the wild-type strain. Under normal culture conditions on PDA plates, the deletion strains Δ*erp1*, Δ*erp2*, Δ*erv14*, Δ*svp26*, and Δ*emp47* exhibited obviously smaller colony diameters than the wild-type strain.

**Fig. 1.**
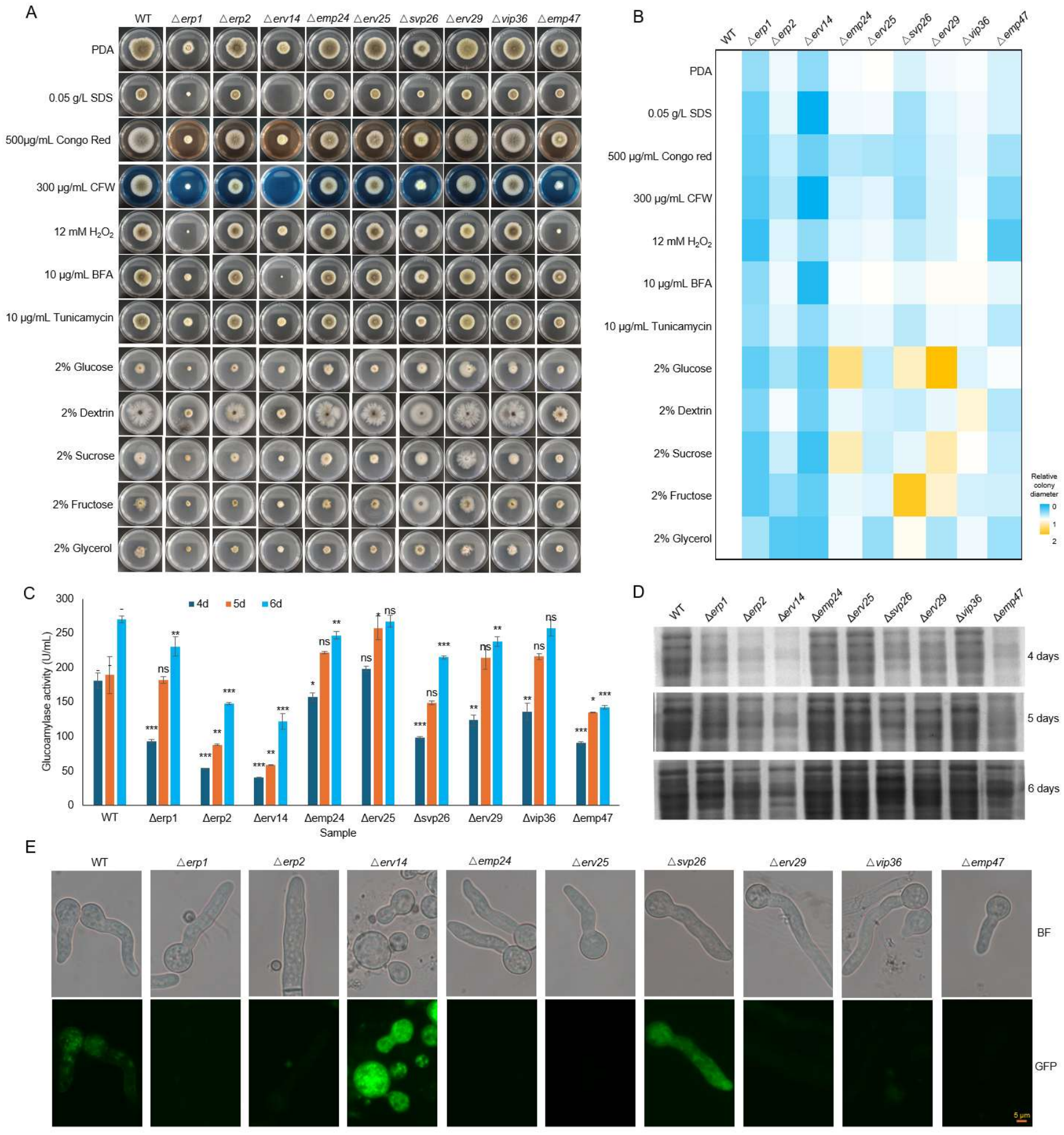
Defects in COPII vesicle receptors affect the growth and secreted protein fermentation of *A. niger*. (A) Plate observation of nine COPII vesicle receptor-deficient *A. niger* strains under cell membrane and cell wall growth stress. (B) Ratio of colony diameter between nine COPII vesicle receptor-deficient strains and wild type. White indicates no significant difference, green represents smaller colony diameter, red refers to larger colony diameter. Darker color means greater discrepancy compared with wild type. (C) Glucoamylase activity of nine *A. niger* strains with defective COPII vesicle cargo receptors from day 4^th^ to 6^th^ of fermentation. *** p < 0.001, ** p < 0.01, * p < 0.05, ns: no significant difference. (D) SDS-PAGE detection of secreted proteins from day 4^th^ to 6^th^ of fermentation. (E) Effects on the localization of GlaA-meGFP in *A. niger* COPII vesicle receptor-deficient strains under the stress of protein transport (20 μg/mL BFA).

Cell membrane and cell wall stress tolerance assays were performed using media supplemented with SDS, Calcofluor White (CFW), and Congo red (Fig. 1A and Fig. 1B). The results showed that the Δ*erp1* and Δ*erv14* were highly sensitive to cell membrane and cell wall stress. In addition, these two strains, Δ*erp1* together and the Δ*emp47*, exhibited severe growth defects under oxidative stress. Specifically, almost no growth was observed for these mutants under treatment with 12 mM H_2_O_2_, demonstrating their critical vulnerability to oxidative damage. Moreover, the Δ*erv14* showed the most severe growth inhibition under BFA (brefeldin A)-induced protein transport blockage, suggesting that Erv14 plays a central role in resisting BFA-associated secretory pathway dysfunction. Notably, Δ*svp26* exhibited unique spherical colony morphology on media with different carbon sources, distinctly different from the diverse growth phenotypes of other mutant strains, implying that Svp26 is closely associated with carbon source utilization and adaptive growth in *A. niger*.

To further characterize the functional roles of COPII vesicle cargo receptors in protein secretion of *A. niger*, liquid fermentation cultivation was performed using the 9 receptor deletion strains, and extracellular enzyme secretion levels were quantitatively compared with the wild-type strain. The extracellular glucoamylase activity was determined continuously from day 4 to day 6 of fermentation. The results (Fig. 1C) showed that the deletion of *erp1, erp2, erv14, svp26*, and *emp47* exhibited significantly reduced glucoamylase secretion compared with the wild-type strain during the fermentation period. Furthermore, SDS-PAGE analysis of extracellular proteins collected from fermentation supernatants at the corresponding time points was conducted to verify the changes in secretory protein abundance (Fig. 1D). Consistent with the glucoamylase activity results, the protein abundance of secreted glucoamylase and other extracellular proteins was markedly decreased in the above mutant strains. These results indicated that the COPII cargo receptors Erp1, Erp2, Erv14, Svp26, and Emp47 are essential for efficient extracellular protein secretion and glucoamylase production in *A. niger*, and the absence of these receptors severely impairs the fungal secretory pathway efficiency.

To visually verify the intracellular secretion blockage of glucoamylase in cargo receptor-deficient strains, we monitored intracellular fluorescent signals in both wild-type and mutant strains. As glucoamylase is a classical secreted protein, it is barely accumulated in normal mycelia of wild-type *A. niger*. Under normal culture conditions, deletion of *erv14* already led to detectable intracellular accumulation of glucoamylase, indicating a basal secretion defect (Fig. S1). To further confirm the regulatory roles of cargo receptors in secretory transport, BFA was applied to aggravate the trafficking blockade. Following treatment with 20 μg/mL BFA, faint intracellular fluorescence was observed in wild-type mycelia, suggesting that BFA treatment successfully impeded the conventional glucoamylase secretory process in the wild-type strain. Notably, the Erv14 and Svp26 deletion strains exhibited extremely strong intracellular glucoamylase fluorescence signals after BFA intervention. Dramatic intracellular accumulation of glucoamylase was clearly visualized in the mycelia of these two mutants (Fig. 1E). These fluorescence observations further demonstrated that Erv14 and Svp26 are tightly associated with the intracellular trafficking and secretion of glucoamylase in *A. niger*.

Collectively, these functional analyses demonstrated that deletion of the COPII vesicle cargo receptors Erp1, Erp2, Erv14, Svp26, and Emp47 significantly impairs growth, environmental adaptability and fermentation in *A. niger*. Especially, Δ*erv14* and Δ*svp26* showed intracellular retention of glucoamylase. These results highlighted the indispensable roles of these cargo receptors in maintaining normal fungal growth and protein secretion.

### 3.2. SarA and Sec24 are essential regulators of growth and secretion

To investigate the assembly process of COPII vesicles in *A. niger*, we performed transcriptional inhibition analysis targeting the small GTPase SarA, the COPII vesicle receptor Sec24, and the SarA GEF Sec12. First, a CRISPRi-Mxi1 transcriptional inhibition system was optimized in this study (Fig. 2A) to monitor those essential genes. Single-guide RNAs (sgRNAs) targeting the Transcription start site (TSS) locus and plasmids expressing the dCas9-Mxi1 complex were constructed and transformed, and corresponding transcriptional inhibition strains of each gene were successfully obtained. Quantitative transcriptional detection showed that the inhibition efficiency of SarA 7 reached 82%, while the inhibition efficiency of Sec12 17 and Sec24 12 were 68% and 93%, respectively, as shown in Fig. 2B and Fig. 2C.

**Fig. 2.**
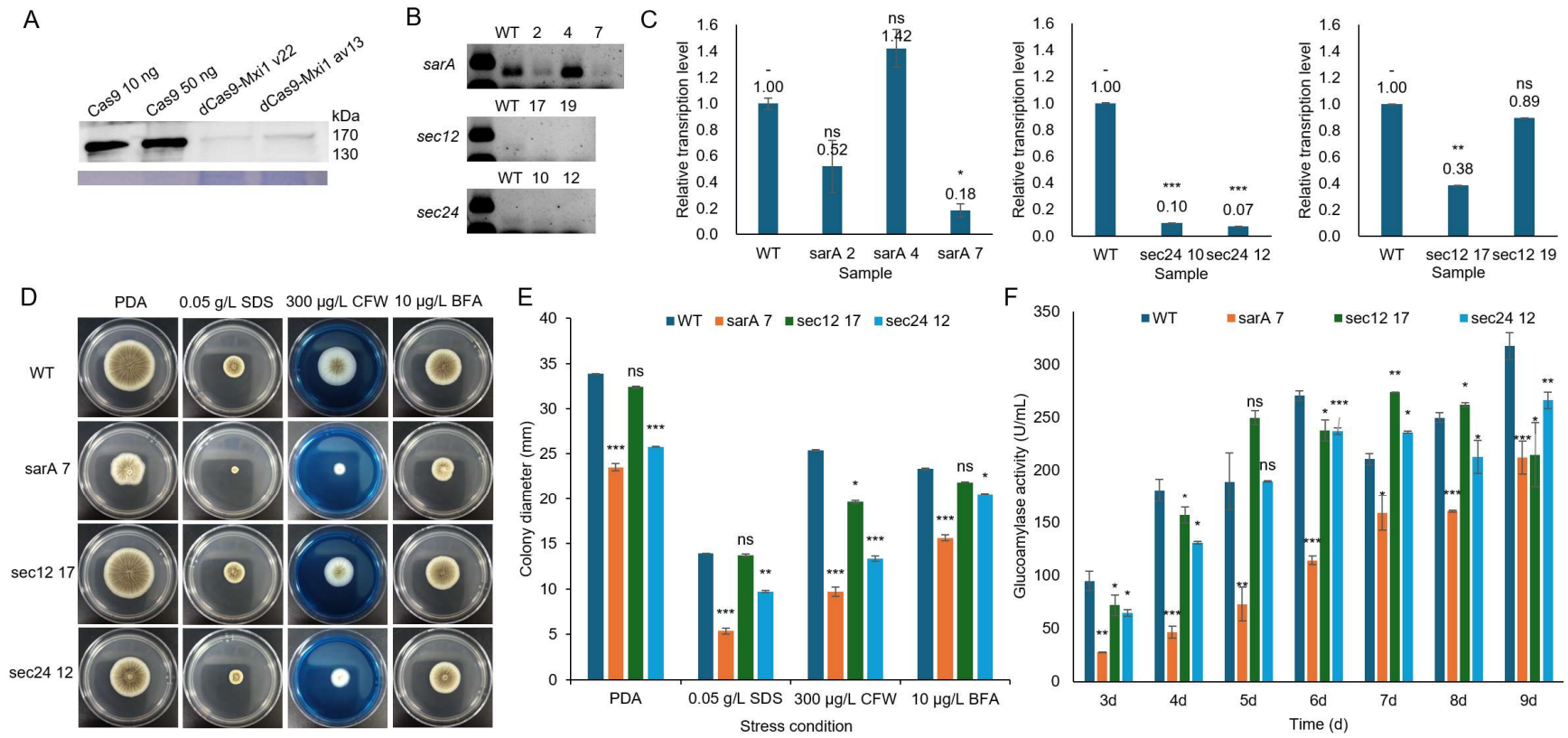
Growth and glucoamylase production are markedly inhibited in *A. niger* strains with transcriptional repression of SarA, Sec12 and Sec24. (A) Western blot detection of dCas9-Mxi1 protein. (B) Semi-quantitative PCR analysis of inhibitory effect in SarA, Sec12 and Sec24 sgRNA transformants. (C) Quantitative PCR detection of transcriptional inhibition effect in SarA, Sec12 and Sec24 sgRNA transformants. (D) Colonial phenotypes of SarA, Sec12 and Sec24 sgRNA interference strains under different growth stresses. (E) Colony diameter of SarA, Sec12 and Sec24 interference strains after 5-day cultivation. (F) Time-dependent changes of glucoamylase activity in shake-flask fermentation of SarA, Sec12 and Sec24 interference strains. *** p < 0.001, ** p < 0.01, * p < 0.05, ns: no significant difference.

Subsequently, phenotypic verification of the above three inhibitory strains was carried out (Fig. 2D and Fig. 2E). Plate growth assays demonstrated that the growth rate of the SarA 7 was significantly slower than that of the wild-type strain for 31% in the PDA plate. Similarly, the Sec24 12 exhibited retarded growth for 24% in the PDA plate. However, transcriptional inhibition of Sec12 exerted no obvious effect (4% decrease) on the growth of *A. niger*. What’s more, SarA 7 and Sec24 12 are susceptible to CFW, SDS and BFA.

In addition, the extracellular glucoamylase activity of all strains was determined to evaluate the protein secretion capacity. The results showed that glucoamylase activity at the 6^th^ day was sharply decreased by 58% in the SarA 7 and significantly reduced by 12% in the Sec24 12 and Sec12 17, compared with the wild type (Fig. 2F). Collectively, these phenotypic results indicate that the small GTPase SarA and the COPII vesicle inner subunit Sec24 are essential for normal growth, development, and protein secretion in *A. niger*. Among the three genes inhibition, SarA exhibited the most critical function for growth and protein secretion, followed by Sec24, whereas Sec12 had a negligible effect on fungal growth but significant glucoamylase secretion under the tested conditions.

### 3.3. Proximity labeling reveals SarA and Sec24 networks

To initiate proximity labeling in *A. niger*, TurboID was expressed. The proximity labeling workflow was shown as Fig. 3A. TurboID was expressed under the control of the strong promoter Pna/TPI at the high expressed *amyA* genomic locus to ensure the protein express and activities. As illustrated in Fig. 3B, biotinylated proteins in the total protein extracts of *A. niger* were detected under different conditions using Streptavidin-Horseradish Peroxidase (SA-HRP). Compared to the negative controls-which included conditions with only biotin or only TurboID expression-significant biotinylated proteins were detected only in the presence of both biotin and TurboID. This result indicated the successful expression of the active TurboID protein in *A. niger*.

**Fig. 3.**
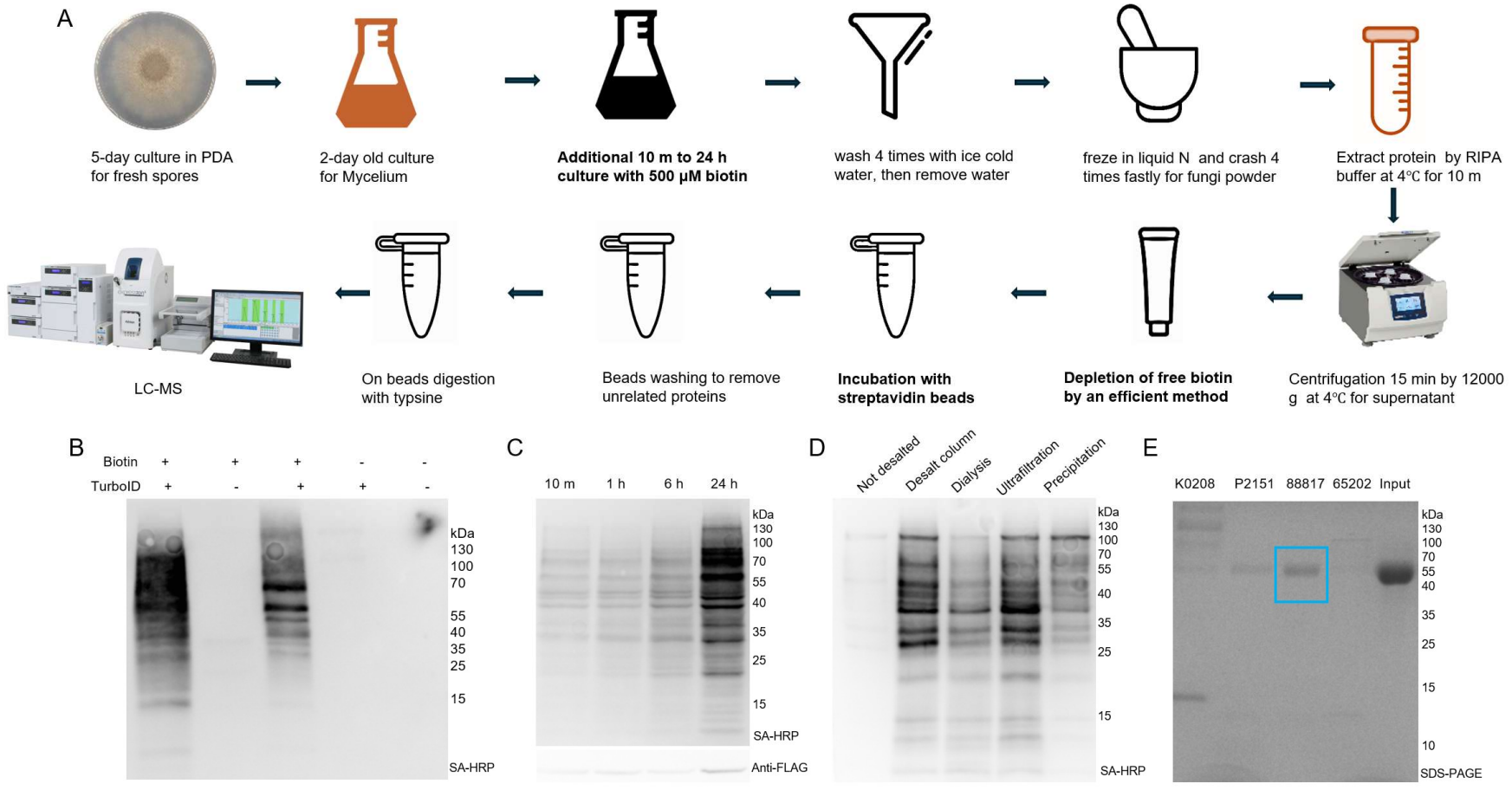
Establishment and optimization of proximity labeling technology in *A. niger*. (A) Process of biotinylation and enrichment detection of intracellular proteins in *A. niger*. Red-labeled steps including biotinylation, free biotin removal and biotinylated protein enrichment are the key optimized procedures in this study. (B) Detection of biotinylated proteins in *A. niger* under different conditions. (C) Effect of biotin treatment duration on protein biotinylation. (D) Comparison of adsorption efficiency of protein L by different magnetic beads. (E) Influence of free biotin removal methods on enrichment efficiency of biotinylated proteins.

To improve the detection quality and reduce non-specific enrichment for optimal proximity labeling performance in *A. niger*, we optimized three key steps in the workflow. First, we compared the effect of biotin treatment duration on the biotinylation of intracellular proteins. As shown in Fig. 3C, the concentration of biotinylated proteins in *A. niger* increased over time, with the optimal effect observed after an additional 6 hours of biotin treatment. To evaluate the differences in the effectiveness of free biotin removal, we compared the enrichment of biotinylated proteins from equal amounts of total protein subjected to different treatment methods using streptavidin magnetic beads. The more thoroughly free biotin is removed, the less interference occurs with streptavidin adsorption, resulting in a higher concentration of enriched biotinylated proteins. As shown in Fig. 3D, the PD-10 desalting column (Catalog No. 89893, Thermo Fisher) and ultrafiltration were the most effective methods for biotin removal, followed by dialysis. Then, we compared the adsorption capacity of streptavidin beads from different brands for the biotinylated standard protein, Protein L. As shown in Fig. 3E, streptavidin magnetic beads (Catalog No. 88817, Thermo Fisher) performed the best. Their enrichment capacity was 2.5 times that of the beads from Beyotime (Catalog No. P2105). In addition, streptavidin agarose beads exhibit similar performance in enriching biotinylated standard protein. In brief, we successfully expressed TurboID in *A. niger* and detected the resulting biotinylated proteins. We also optimized key experimental parameters, including biotinylation duration, biotin removal methods and enrichment procedures for biotinylated proteins.

To study the interactions of SarA and further optimize the proximity labeling technology in *A. niger*, we compared two expression systems for SarA-TurboID: an autonomously replicating plasmid (pFC330) and genomic integration at the *pyrG* locus. Although the plasmid-based system yielded substantially higher SarA-TurboID protein levels (Fig. S2A), the biotinylation patterns of intracellular proteins were similar between the two systems (Fig. S2B). Therefore, we used the plasmid-based SarA-TurboID for subsequent enrichment (Fig. S2C) and mass spectrometry identification. To further elucidate the relationship between the small GTPase SarA, COPII vesicle assembly, and protein secretion, systematic analysis of SarA-TurboID proximal proteins was performed, with the proximal proteins in strain expressing free TurboID as the control. Volcano plot analysis revealed a total of 176 significantly differential proteins between the control and SarA experimental groups (Fig. 4A and Fig. 4B). Subcellular localization annotation in Fig. 4C showed that 59 of these 176 differential proteins were localized to ER, indicating that SarA executes predominant biological functions within the ER compartment.

**Fig. 4.**
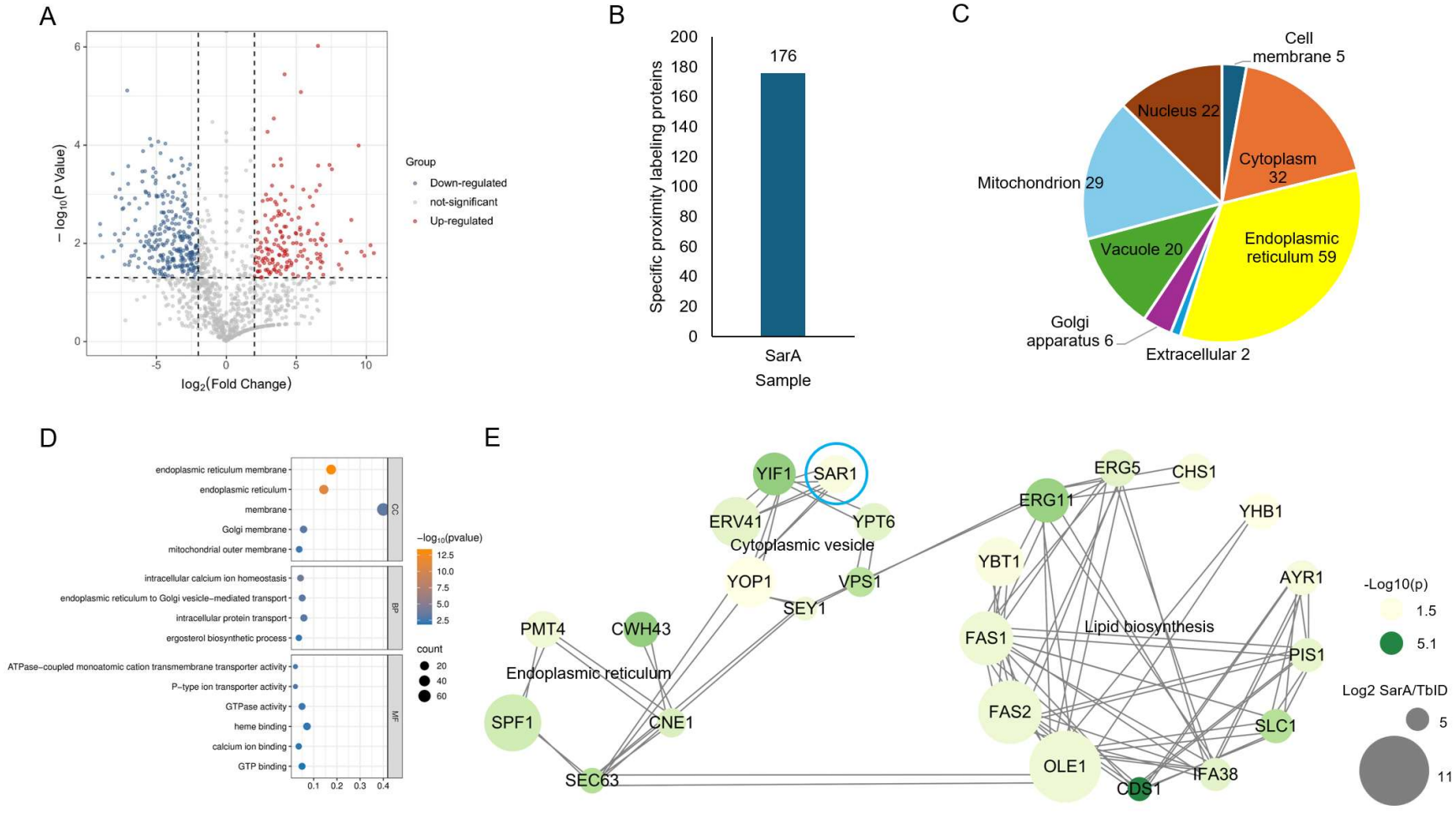
Proximity protein screening and bioinformatic analysis of small GTPase SarA in *A. niger* based on proximity labeling. (A) Differential analysis of specific proximity-labeled biotinylated proteins identified by SarA-TurboID versus free TurboID control. Red dots represent specific proteins with P<0.05 and abundance over twice that of the control. (B) Number of unique adjacent proteins of SarA (excluding non-specific ribosome-related proteins). (C) Subcellular localization prediction of 176 unique adjacent proteins of SarA via DeepLoc. (D) GO enrichment scatter plot of 176 unique adjacent proteins of SarA. (E) Interaction network of 50 proteins with significant differences among SarA-specific adjacent proteins. All nodes are annotated with homologs of model fungus *S. cerevisiae*. Yeast homolog Sar1 of SarA is marked in red. Node size indicates fold change relative to control, and node color represents P value variation.

Consistently, GO functional enrichment analysis demonstrated that SarA proximal proteins were mainly annotated to ER-related cellular components, including ER membrane and vesicular membrane structures (Fig. 4D). This result confirmed that SarA is predominantly distributed at the ER exit sites, which represents the core location for COPII vesicle assembly and budding. Furthermore, protein–protein interaction (PPI) network analysis classified the SarA proximal proteins into three major functional modules: ER quality control components, intrinsic COPII vesicle structural proteins, and lipid metabolism-related proteins (Fig. 4E). These network results suggested that SarA-mediated COPII vesicle initiation is closely coupled with multiple ER biological processes, including ER protein quality control, vesicle structural assembly, and ER lipid biosynthesis, thereby supporting efficient COPII vesicle biogenesis and downstream secretory trafficking in *A. niger*.

To investigate Sec24, we constructed a Sec24-TurboID strain and performed proximity labeling proteomics (Fig. S3). Besides, subcellular localization analysis showed that Sec24 was distributed in specific intracellular regions (Figure S3B). With the free TurboID strain as a control, a total of 55 specific proximal proteins were identified (Fig. 5A and Fig. 5B). Subcellular localization analysis showed that these proteins were distributed across multiple intracellular compartments (Fig. 5C). Among them, 30 proteins were annotated as cytoplasmic proteins, while 8 proteins were localized to the endoplasmic reticulum and another 8 proteins were in the nucleus. GO enrichment of Sec24 proximal proteins confirmed their canonical roles in ER-to-Golgi trafficking, COPII vesicle assembly, and ER exit site formation (Fig. 5D). Beyond these expected functions, PPI network analysis further revealed associations with oxidoreductase activity and glycolysis-dependent energy pathways (Fig. 5E).

**Fig. 5.**
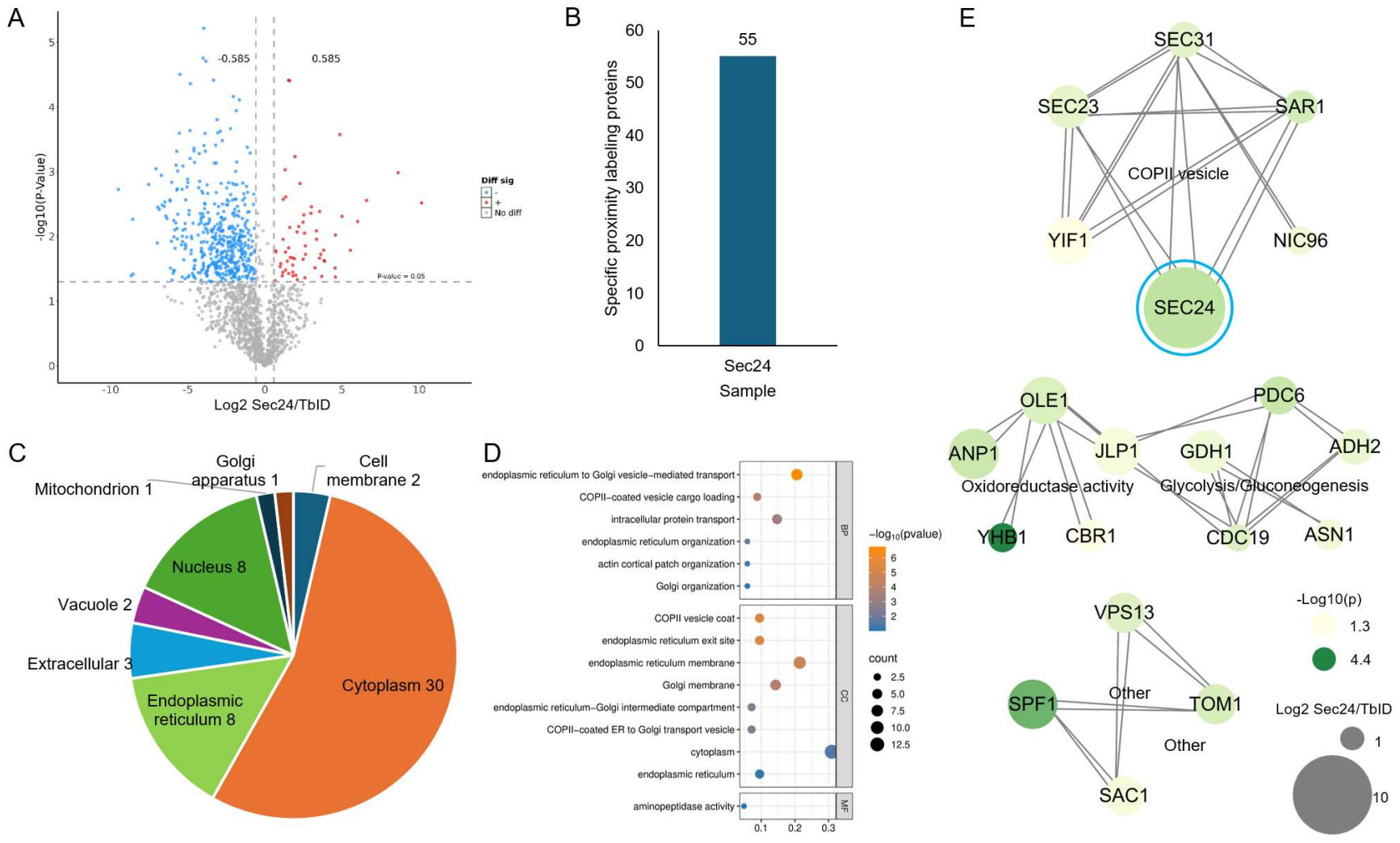
Proximity protein screening and bioinformatic analysis of Sec24 in *A. niger* based on proximity labeling. (A) Differential analysis of specific proximity-labeled biotinylated proteins from Sec24-TurboID and free TurboID control. Red dots indicate specific proteins with P<0.05 and abundance more than twice the control level. (B) Quantity of unique adjacent proteins of Sec24 (excluding non-specific ribosomal proteins). (C) DeepLoc subcellular localization prediction of 55 unique adjacent proteins of Sec24. (D) GO clustering scatter plot of 55 unique adjacent proteins of Sec24. (E) Interaction network of 50 significantly differential proteins among Sec24-specific adjacent proteins. All nodes correspond to homologs in *S. cerevisiae*. Node size stands for fold change, and node color represents P value.

Together, these results established proximity labeling as a powerful tool for dissecting the COPII machinery in *A. niger*. The distinct functional networks of SarA (quality control/lipid) and Sec24 (energy/ER homeostasis) prompted us to further investigate the cargo receptors that mediate client protein export.

### 3.4. Functional divergence of COPII cargo receptors Erp1, Erv14 and Svp26

To systematically explore the molecular functions of COPII vesicle cargo receptors in *A. niger*, transcriptome sequencing was performed on the five key cargo receptor deletion strains Δ*erp1*, Δ*erp2*, Δ*erv14*, Δ*svp26* and Δ*emp47*, which was identified through previous plate phenotypic assays and liquid fermentation experiments (Fig. 1). Transcriptomic differences between each mutant strain and the wild-type strain were comprehensively analyzed during liquid fermentation for the third day. Among them, overall transcriptomic variation analysis showed that the Δ*erp1* and Δ*erv14* exhibited the most significant transcriptional differences compared with the wild-type strain (Fig. 6A), demonstrated that Erp1 and Erv14 serve as the core functional COPII cargo receptors governing cellular transcription and metabolism in *A. niger*.

**Fig. 6.**
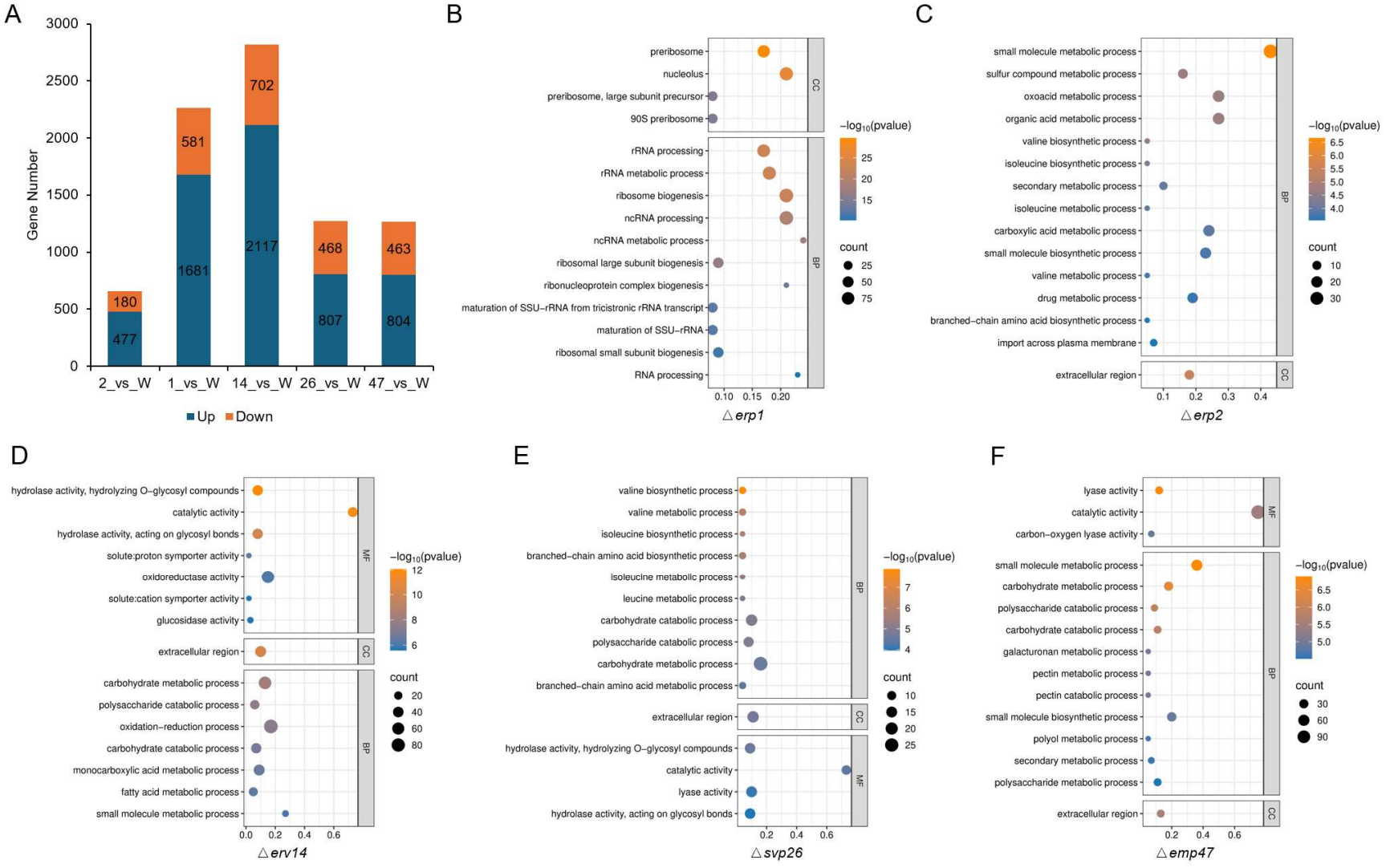
RNA-seq of COPII vesicle receptor-deficient strains of *A. niger*. (A) Statistical histogram of transcriptomic expression differences between COPII vesicle receptor-deficient strains Δ*erp1*, Δ*erp2*, Δ*erv14*, Δ*svp26*, Δ*emp47* and *A. niger* Δ*kusA*. (B) GO enrichment analysis of top 15 differentially expressed genes in Δ*erp1*. (C) GO enrichment analysis of top 15 differentially expressed genes in Δ*erp2*. (D) GO enrichment analysis of top 15 differentially expressed genes in Δ*erv14*. (E) GO enrichment analysis of top 15 differentially expressed genes in Δ*svp26*. (F) GO enrichment analysis of top 15 differentially expressed genes in Δ*emp47*.

Functional enrichment analysis revealed distinct transcriptional regulatory characteristics among different receptor-deficient strains. Transcriptomic changes induced by Erp1 deletion were primarily enriched in pathways associated with ribosome biogenesis and rRNA process (Fig. 6B). For the Δ*erp2*, transcriptomic variation was predominantly concentrated in small molecule metabolic processes (Fig. 6C). In contrast, the differentially expressed genes of the Δ*erv14* were mainly enriched in protein glycosylation modification and ER-related pathways (Fig. 6D). Similarly, Svp26 and Emp47 deletion mainly affected polysaccharide metabolism and small molecule metabolic pathways (Fig. 6E and Fig. 6F). These results indicated that the deletion of different COPII cargo receptors triggers unique transcriptional reprogramming in *A. niger*, with each receptor regulating distinct cellular metabolic and secretory pathways.

To characterize cargo receptor functions, we constructed TurboID fusions of Erp1, Erv14 and Svp26 in their respective deletion backgrounds. Each fusion rescued the secretory defect (Fig. S4A). Proximity labeling followed by mass spectrometry identified dozens of specific proximal proteins for each receptor after background subtraction with the free TurboID control (Fig. S4B–S4D). Further analysis of the specific proximal proteins revealed distinct subcellular distribution and functional characteristics among the three cargo receptors. The unique interacting proteins of Erp1 were predominantly localized to mitochondria and were significantly enriched in mitochondrial membrane components (Fig. 7A and Fig. 7B). In contrast, the specific proximal proteins of Erv14 were mainly distributed in the cell membrane and ER, with functional clusters highly enriched in endoplasmic reticulum membrane and endoplasmic reticulum structural components (Fig. 7C and Fig. 7D). For Svp26, its specific proximal proteins primarily resided in the nucleus and cytoplasm, and the corresponding GO terms were mainly enriched in protein dimerization activity and cytoplasmic structural components (Fig. 7E and Fig. 7F).

**Fig. 7.**
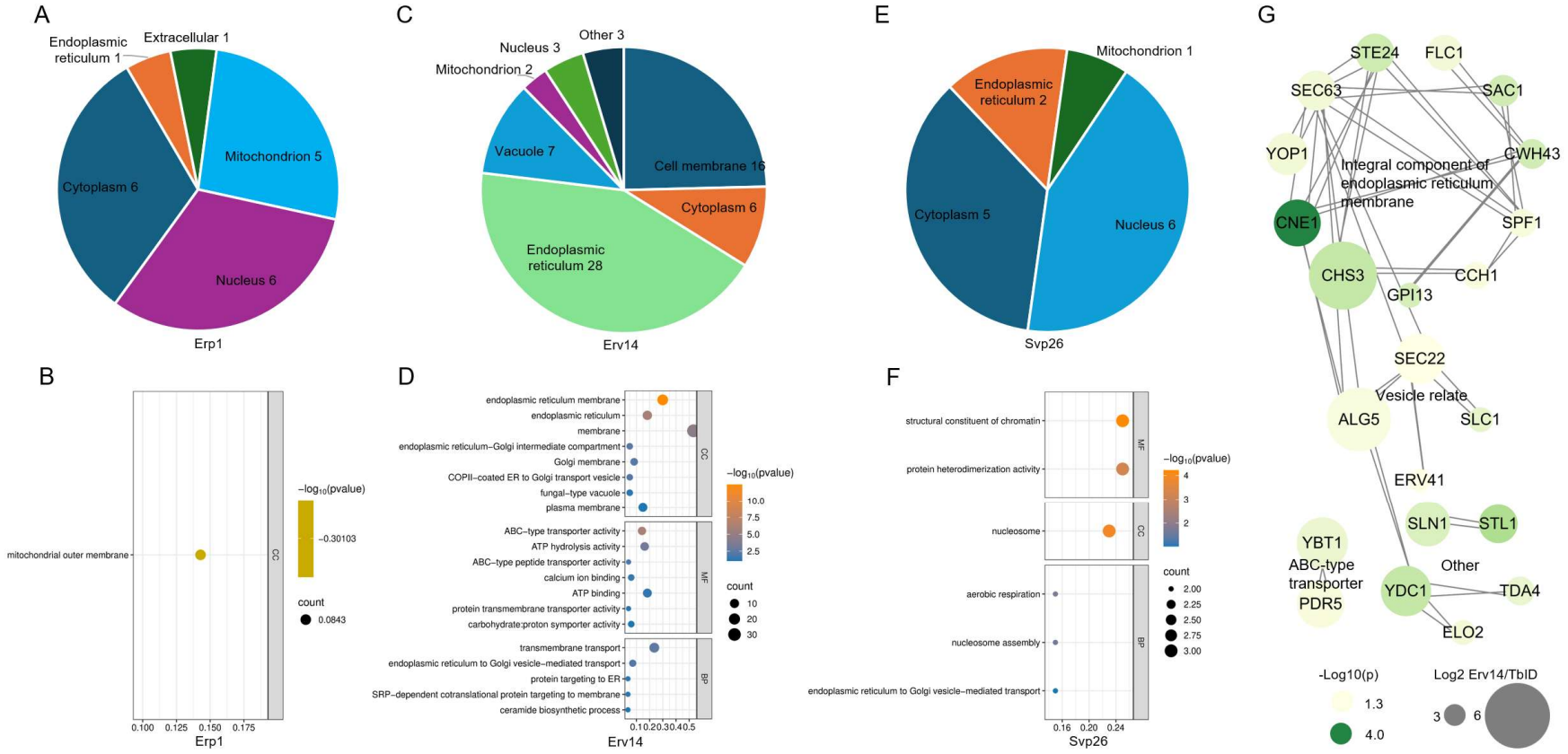
Subcellular localization and GO clustering of unique proximal proteins of Erp1, Erv14 and Svp26 in *A. niger*. (A) DeepLoc subcellular localization prediction of 19 unique proximal proteins of Erp1. (B) DAVID GO clustering enrichment of 19 unique proximal proteins of Erp1. (C) DeepLoc subcellular localization prediction of 64 unique proximal proteins of Erv14. (D) Top 15 DAVID GO clustering enrichment of 64 unique proximal proteins of Erv14. (E) DeepLoc subcellular localization prediction of 14 unique proximal proteins of Svp26. (F) DAVID GO clustering enrichment of 14 unique proximal proteins of Svp26. (G) Interaction network of 50 significantly unique proximal proteins of *A. niger* Erv14, all nodes were annotated with homologs of the model fungus *S. cerevisiae*. Node size represents fold change relative to control, and node color indicates P value variation. Network analysis was not performed for Erp1 and Svp26 due to their limited number of unique proximal proteins.

To further integrate and clarify the biological functions of Erv14-associated proteins, a protein–protein interaction network of Erv14-specific proximal proteins was constructed (Fig. 7G). Functional clustering analysis showed that these proximal proteins were mainly grouped into three core functional categories, including ATP-dependent protein transport, vesicle trafficking processes, and integral endoplasmic reticulum membrane components. Collectively, the differences in subcellular localization, functional annotation and interaction network of the proximal proteins strongly demonstrated that Erp1, Erv14, and Svp26 perform divergent biological functions in *A. niger*.

### 3.5. Factors influencing the secreted protein glucoamylase transport in *A. niger*

To investigate the secretory pattern of the secreted proteins glucoamylase (GlaA) in *A. niger*, glucoamylase was labeled with green fluorescent protein (meGFP) for in situ visualization of its trafficking and secretion. In the wild-type strain, the GlaA-meGFP fusion protein showed no obvious intracellular fluorescence (Fig. 8A), consistent with the rapid ER-to-Golgi transport typical of efficiently secreted glucoamylase. In contrast, robust intracellular fluorescence was clearly observed when ER retention signal HDEL was fused to the GlaA-meGFP protein. This observation indicated that the exogenous ER retention signal could mediate the retrograde transport of glucoamylase from the Golgi apparatus back to ER. The established fluorescence tracing system with protein ER retention provided a reliable tool for subsequent comparative analysis of protein secretory trafficking in *A. niger*.

**Fig. 8.**
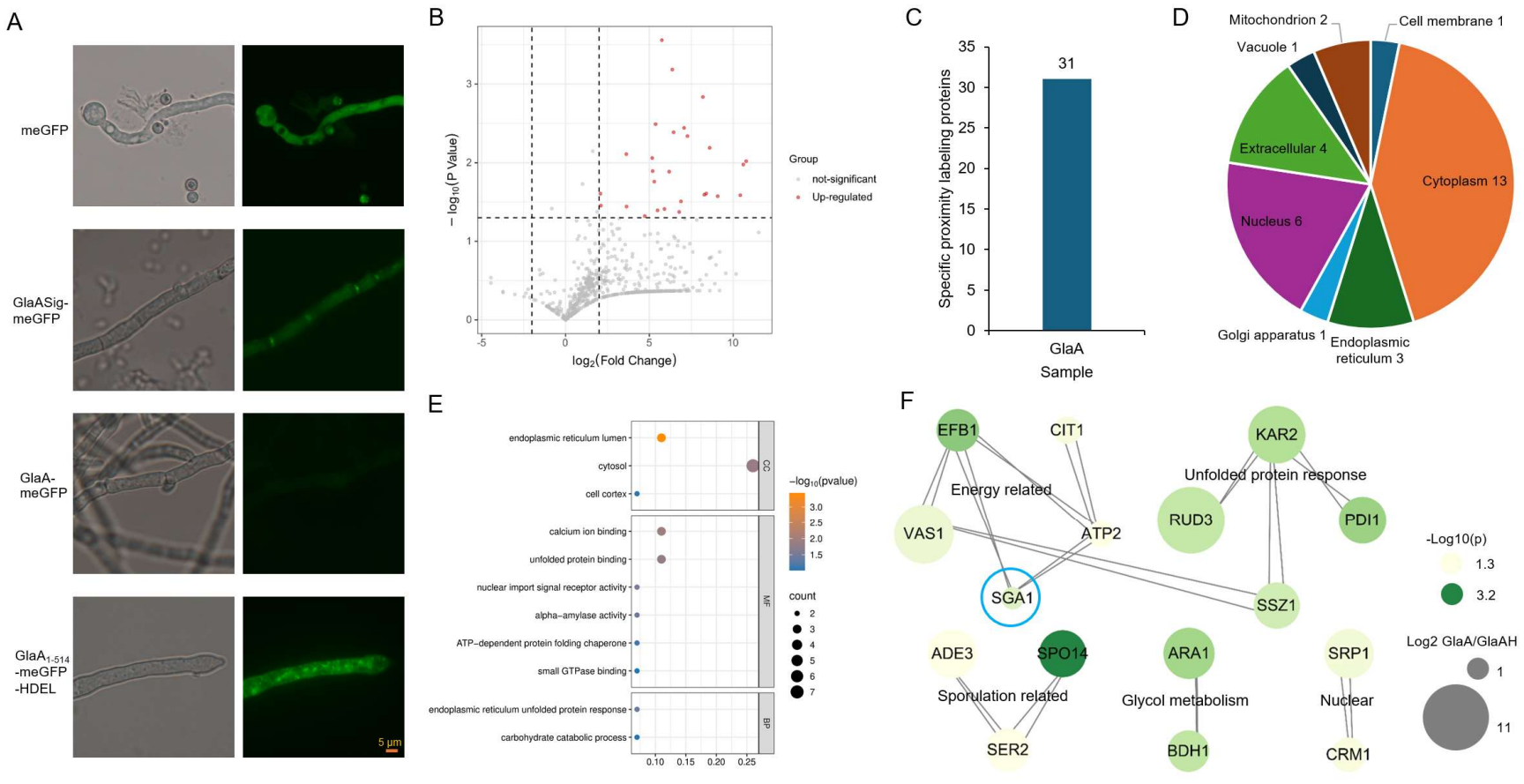
Detection and Analysis of Biotinylated Proteins of GlaA_1-514_-TurboID and GlaA_1-514_-TurboID-HDEL. (A) Fluorescence of glucoamylase in different forms of *A. niger*. (B) Comparative differential analysis of specific proximal labeled proteins between GlaA_1-514_-TurboID and GlaA_1-514_-TurboID-HDEL. Red dots indicate specific proximal proteins with P<0.05 and over two-fold abundance relative to control. (C) Quantity of unique proximal proteins of GlaA_1-514_ versus GlaA_1-514_-HDEL. (D) DeepLoc subcellular localization prediction of unique proximal proteins of GlaA_1-514_-TurboID and GlaA_1-514_-TurboID-HDEL. (E) Fluorescence of glucoamylase in different forms. (F) Interaction network of unique proximal proteins of GlaA_1-514_-TurboID and GlaA_1-514_-TurboID-HDEL. All nodes were aligned to homologs in *S. cerevisiae*. SGA1 is the homologous protein of GlaA. Node size represents fold change versus control, and node color indicates variation of P value.

To clarify the key factors regulating glucoamylase secretion in *A. niger*, the proximity labeling dataset of ER-retained glucoamylase was used as a background control to screen unique interacting proteins specifically involved in the dynamic secretion process of native glucoamylase. In total, 31 specific proximal proteins were identified for dynamically secreted glucoamylase (Fig. 8B and Fig. 8C). Subcellular localization analysis indicated that these unique proteins were mainly distributed in the cytoplasm and secretory compartments (Fig. 8D). Consistently, GO functional enrichment analysis demonstrated that the corresponding biological pathways were primarily associated with the endoplasmic reticulum lumen and cytoplasmic processes (Fig. 8E).

Furthermore, protein interaction network analysis revealed that glucoamylase secretion is tightly correlated with multiple essential cellular processes, including the unfolded protein response (Such as KarA, PdiA), sporulation development, and glycolysis-dependent energy supply pathways (Fig. 8F). To identify factors affecting glucoamylase secretion, we analyzed proximity labeling data from GlaA-TurboID and ER-retained GlaAH-TurboID, with free TurboID as control (Fig. S3C). GlaA specifically associated with six proteins, including ER chaperone PdiA and Ssp120, while GlaAH yielded only four (Fig. S5). Deletion of *ssp120* impaired growth and cell wall stress tolerance (Fig. S5F and Fig. S5G), confirming Ssp120 as a functional node in the secretory pathway.

These results indicated that efficient glucoamylase secretion relies on the coordinated regulation of ER protein homeostasis, developmental processes, and intracellular energy metabolism in *A. niger*. In summary, components of the unfolded protein response (KarA, PdiA), the secretion-associated factor Ssp120, and energy supply were identified as key elements potentially involved in glucoamylase secretion.

## 4. Discussion

The differential phenotypes observed among the nine cargo receptor deletion strains reveal a functional specialization within the COPII trafficking network in *A. niger*. Notably, the severe growth and secretion defects associated with loss of Erp1, Erp2, Erv14, Svp26 and Emp47 suggest that these receptors play non-redundant roles in maintaining secretory efficiency, while the milder phenotypes of other receptor mutants imply functional compensation or secondary roles in this process. Obvious intracellular retention of glucoamylase fluorescence was observed in Erv14 and Svp26 defective strains, further confirming their critical functions in cargo protein trafficking. It has been reported in the literature that deletion of either the Emp47 or Vip36 in *Aspergillus fumigatus* leads to delayed spore germination and aberrant polarized growth (Gao et al., 2022). However, simultaneous knockout of Emp47 and Vip36 in *Aspergillus oryzae* can promote the expression of heterologous proteins (Hoang et al., 2015). In *T. reesei*, P24 and Erv29 facilitate the proper secretion of cellulases (Wang et al., 2025b). While no significant phenotypic alteration was detected in the *A. niger* Δ*erv29* strain, indicating evident functional differentiation of homologous cargo receptors among different fungal species. Consistent with previous reports from our group, Erv14 was verified to positively regulate extracellular enzyme production in *A. niger* (Zheng et al., 2023). Collectively, the study identifies a set of functionally crucial cargo receptors in *A. niger* and reveals species-specific characteristics of fungal vesicle trafficking.

A key insight from the phenotypic comparison is the functional hierarchy among COPII core components. SarA, as the essential activator of vesicle initiation, exerts a dominant effect on both growth and secretion, consistent with its role as the primary molecular switch (Hernandez-Gonzalez et al., 2015). In contrast, Sec24 showed only a moderate impact, likely due to functional redundancy with other Sec24 paralogs in the genome (Shimoni et al., 2000; Pel et al., 2007). This compensatory buffering may be a species-specific adaptation, distinguishing filamentous fungi from yeast systems where Sec24 function appears more singular. Notably, Sec12 repression produced only a minor secretion defect, suggesting that GEF activity may not be rate-limiting under the tested conditions, or that residual SarA activation suffices to sustain basal secretion. Together, these findings reveal a hierarchical regulatory architecture of COPII assembly in *A. niger*, with SarA and Sec24 as the core node and Sec12 playing a modulatory rather than a commanding role.

The study establishes a robust TurboID-based proximity labeling platform tailored for *A. niger*, with optimized biotin incubation, biotin removal, and enrichment conditions. The specificity of the system was validated by the SarA interactome, which recapitulated its known COPII vesicle assembly, confirming that the platform reliably captures physiologically relevant interactions (Hernandez-Gonzalez et al., 2015). Beyond this validation, the platform revealed unexpected functional connections, such as ER-associated functions in lipid metabolism and protein quality control. Sec24, a core COPII coat subunit, associated not only with canonical vesicle trafficking components but also with glycolysis-related factors, suggesting a possible coupling between the secretory machinery and cellular energy metabolism. Interestingly, most cargo receptors, with the notable exception of Emp47, were not detected in the Sec24 interactome, implying that the inner coat subunit and cargo receptors may operate through relatively independent recruitment mechanisms in *A. niger*. Overall, the established proximity labeling system provides a powerful tool for exploring transient and weak protein interactions in the fungal secretory pathway.

A central question in COPII biology is how different cargo receptors achieve functional specificity. By integrating transcriptomics and proximity proteomics, we uncovered distinct functional signatures for individual cargo receptors in *A. niger*, revealing a division of labor that extends beyond the canonical model established in yeast. Erp1 proximal proteins were predominantly mitochondrial, and the deletion triggered upregulation of ribosome biosynthesis genes. This unexpected connection suggests that Erp1 may link COPII-dependent ER export to mitochondrial protein, a role not previously recognized for a COPII cargo receptor. Whether this reflects a physical or regulatory coupling between the ER and mitochondria in *A. niger* warrants further investigation. For Erv14, its established function in transmembrane cargo trafficking in *S. cerevisiae* (Herzig et al., 2012) is likely conserved in *A. niger*: its deletion downregulated ER-related pathways, consistent with a defect in membrane protein export. The severe but incomplete blockade of glucoamylase secretion in Δ*erv14* implies that Erv14 contributes to secretory protein transport indirectly, probably by mediating the trafficking of transmembrane cargoes that are required for efficient secretion. Transcriptomic changes in Δ*svp26* and Δ*emp47* suggested roles in carbohydrate metabolism, a function related with yeast studies where both receptors are involved in glycoprotein trafficking (Margulis et al., 2016; Noda et al., 2019; Tanabe et al., 2019). However, only Δ*svp26* exhibited a glucoamylase secretion defect, whereas Δ*emp47* did not, indicating functional divergence between these two paralogs in *A. niger*.

Beyond receptor-specific functions, this study also uncovered an unexpected subunit-selective interaction pattern within the COPII coat: Emp47 preferentially associated with Sec24, whereas Erp1 and Svp26 specifically bound Sec23 rather than Sec24. This observation challenges the conventional view that cargo receptors interact indiscriminately with the Sec24 inner coat (Pagant et al., 2015; Emmer et al., 2018), and instead suggests that different receptors may engage distinct surfaces of the COPII complex, potentially enabling cargo-specific sorting. This may represent a filamentous fungus-specific adaptation to accommodate the high secretory load characteristic of these organisms.

The GlaA proximity labeling experiment yielded relatively few proximal interactors compared with structural components of the COPII machinery, consistent with the transient nature of cargo passage through the secretory pathway. Notably, the ER-retained GlaA-HDEL (Gordon et al., 2000) captured fewer interactors than the native secreted form, supporting the idea that ER retention restricts the range of compartmental encounters and underscoring the spatial specificity of the proximity labeling data. Differential screening identified factors linked to the unfolded protein response (PdiA, KarA), the secretion-associated protein Ssp120, and energy metabolism as candidates potentially involved in glucoamylase secretion. Phenotypic validation confirmed that Ssp120 is essential for growth and stress resistance, supporting a functional role beyond mere association. Interestingly, no direct interaction between GlaA and canonical COPII cargo receptors was detected. However, given that Ssp120 has been reported to interact with Emp47 (Margulis et al., 2016), we propose that cargo receptors may influence secretory cargo trafficking not through direct binding to the cargo itself, but rather through auxiliary factors such as Ssp120. This model suggests a layer of regulatory complexity in the COPII trafficking network that has not been fully appreciated in *A. niger*.

Several limitations should be acknowledged. First, although our proximity labeling identified high-confidence interactors in *A. niger*, traditional point-to-point biochemical validation (e.g., co-immunoprecipitation) is still lacking, especially for transmembrane cargo receptors. Second, the preferential binding of Erp1 and Svp26 to Sec23 over Sec24 suggests an alternative cargo-sorting mechanism, but the structural basis remains unknown. Third, while we identified Erv14 and Svp26 as key regulators of glucoamylase secretion, it remains unclear whether their specificity can be engineered to enhance the production of heterologous proteins. Addressing these questions in future studies will further advance the mechanistic understanding and application potential of the COPII network in filamentous fungi.

## Conclusion

In summary, our report comprehensively investigates COPII vesicle, cargo receptors, and their functional roles in *A. niger* secretory pathway. This study systematically dissects COPII vesicle trafficking in *A. niger*, identifying cargo receptors Erp1, Erv14, Svp26 and Emp47 as essential for growth and protein secretion. Besides, glucoamylase was retained intracellularly in Δ*erv14* and Δ*svp26* mutants. Using TSS sgRNA-based CRISPRi and a newly introduced TurboID proximity labeling workflow tailored for *A. niger*, we reveal that SarA coordinates ER quality control with lipid synthesis, while Sec24 links to energy metabolism. Integrated omics further assign receptor functions: Erp1 to mitochondrial proteins, Erv14 to membrane trafficking, and Svp26 to carbon-source transport. Unexpectedly, Erp1 and Svp26 preferentially bind Sec23 over Sec24, uncovering an alternative cargo-sorting mechanism within the COPII coat. What’s more, proximity labeling indicated that glucoamylase secretion relies on unfolded protein response factors (PdiA, KarA) and the protein Ssp120. These findings fundamentally advance our understanding of fungal protein secretion.

## CRediT authorship contribution statement

Futi Bi: Writing - original draft, Writing - review & editing, Methodology, Formal analysis, Investigation, Conceptualization, Visualization. Junwei Zheng: Investigation, Writing - review & editing. Yuzhu Ye: Writing - review & editing. Bin Wan: Conceptualization, Resources. Li Pan: Conceptualization, Supervision, Writing - Original draft, Writing - review & editing, Resources, Project administration, Funding acquisition.

## Acknowledgements

This work was supported by the National Natural Science Foundation of China (grant number 32270046). The authors extend their gratitude to Dr. li-lin Du from National Institute of Biological Sciences, Beijing, for the assistance on TurboID-MS.

## Appendix A. Supporting information

Supplementary data associated with this article can be found in the supplementary Materials. Supplementary Materials file 1: Figure S1-S5 and Table S1-S5. Data S1: Transcriptomic differences between the control group and samples collected on the third day of fermentation of *A. niger* COPII vesicle cargo receptor-deficient strains Δ*erp1*, Δ*erp2*, Δ*erv14*, Δ*Svp26* and Δ*emp47*. Data S2: Proximity labeling proteomics data of SarA, Sec24, Erp1, Erv14, Svp26, GlaA and GlaAH, with the strain expressing free TurboID as the positive control in *A. niger*.

## Data availability

All data and code needed to evaluate and reproduce the results in the paper are present in the paper or the Supplementary Materials. Processed transcriptome and proximity labeling proteome data are provided in the Supplementary Materials. Raw sequencing and mass spectrometry data are available from the corresponding author upon reasonable request. This study did not generate new materials or custom code.

## Declaration of generative AI and AI-assisted technologies in the manuscript

During the preparation of this work the authors used DeekSeek in order to language refinement. After using this tool, the authors reviewed and edited the content as needed and take full responsibility for the content of the published article.

