## Supplementary material for "Erv14 and Svp26 regulate extracellular secreted protein and COPII networks by proximity labeling in *Aspergillus niger*": Supplmental Materials file 1

E-mail: btlipan@scut.edu.cn (Li Pan)

### Content

**Fig. S1.** Effects on the localization of GlaA-meGFP in *A. niger* COPII vesicle receptor-deficient strains under the stress of protein transport (20 μg/mL BFA).

**Fig. S2.** Establishment and optimization of proximity labeling technology in *A. niger*. (A) Detection of expression differences between episomal and integrated SarA-TurboID fusion protein. (B) Intracellular protein biotinylation assay mediated by episomal and integrated SarA-TurboID. (C) Enrichment of biotinylated proteins in SarA-TurboID recombinant strains.

**Fig. S3.** Detection of Sec24-TurboID fusion protein and enrichment of biotinylated proteins. (A) Optimization and detection of enrichment conditions for Sec24-TurboID fusion protein. TurboID was used as positive control, and optimized conditions are shown in supplemental material Table S5. (B) Fluorescent subcellular localization of Sec24 in *A. niger*. (C) Enrichment of proximity-labeled biotinylated proteins in strains expressing TurboID-fused Sec24, GlaA and GlaAH. SarA was also analyzed with the same batch of TurboID as positive control.

**Fig. S4.** Detection and enrichment of proximity-labeled proteins of Erp1, Erv14 and Svp26 in *A. niger*. (A) Effects of *A. niger* strains Δ*erp1* expressing Sig-TurboID-Erp1, Δ*erv14* expressing Erv14-TurboID and Δ*svp26* expressing Svp26-TurboID on glucoamylase activity after 6-day fermentation. *** $p < 0.001$, ** $p < 0.01$, * $p < 0.05$, ns: no significant difference. (B) Enrichment and residual detection of biotinylated proteins in complemented strains with Erp1/Erv14/Svp26-TurboID in corresponding defective strains of *A. niger*. (C) Differential analysis of specific proximity-labeled biotinylated proteins of Erp1, Erv14 and Svp26 versus free TurboID control. Red dots represent specific proteins with $P<0.05$ and abundance more than twice that of the control group. (D) Quantitative comparison of unique adjacent proteins of Erp1, Erv14, Svp26 and Emp47, with non-specific ribosomal proteins excluded.

**Fig. S5.** Detection and analysis of biotinylated proteins of $GlaA_{1-514}$ (GlaA) and $GlaA_{1-514}$-HDEL (GlaAH). (A) Detection of $GlaA_{1-514}$-TurboID fusion protein in *A. niger*. (B) Comparative differential analysis of specific proximal labeled biotinylated proteins identified in $GlaA_{1-514}$ and $GlaA_{1-514}$-HDEL versus free TurboID control. Red dots represent specific proximal proteins with $P<0.05$ and abundance more than twice that of the control group. (C) Quantitative comparison of unique proximal proteins of $GlaA_{1-514}$ and $GlaA_{1-514}$-HDEL. (D) Comparative DeepLoc subcellular localization prediction of unique proximal proteins of $GlaA_{1-514}$ and $GlaA_{1-514}$-HDEL. (E) Comparison of interaction networks of specific proximal labeled proteins of $GlaA_{1-514}$ and $GlaA_{1-514}$-HDEL (downloaded and annotated directly from String database after homology matching). (F) Growth differences of *A. niger* Δ*ssp120* (Ssp120: GlaA proximal protein) under SDS, CFW and BFA stress. G Colony diameter of Δ*ssp120* under plate stress conditions.

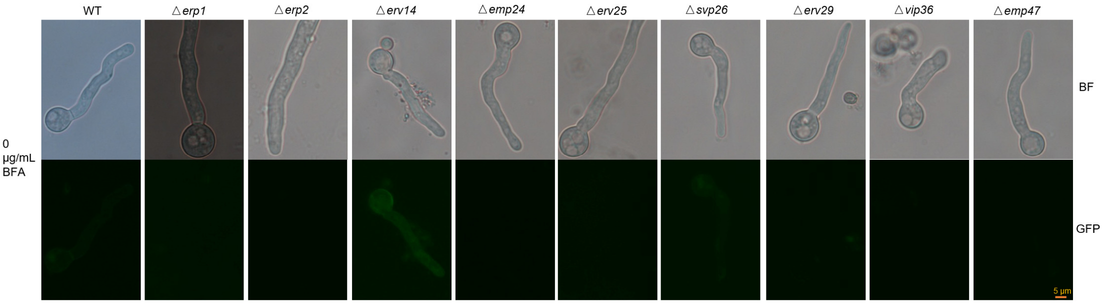

WT
△*erp1*
△*erp2*
△*erv14*
△*emp24*
△*erv25*
△*svp26*
△*erv29*
△*vip36*
△*emp47*
0 μg/mL BFA
BF
GFP
5 μm


**Fig. S1.**

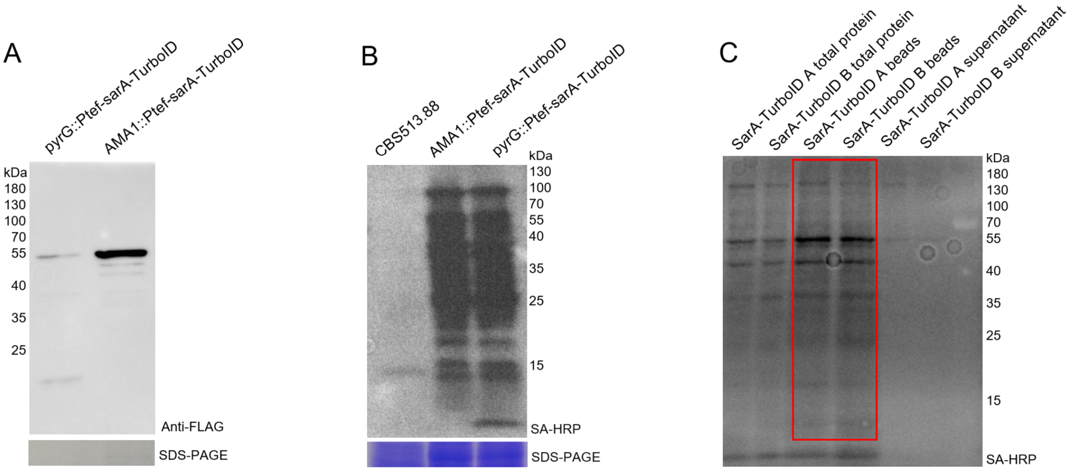

A
pyrG::Ptef-sarA-TurboID
AMA1::Ptef-sarA-TurboID
kDa
180
130
100
70
55
40
35
25
Anti-FLAG
SDS-PAGE
B
CBS513.88
AMA1::Ptef-sarA-TurboID
pyrG::Ptef-sarA-TurboID
kDa
130
100
70
55
40
35
25
15
SA-HRP
SDS-PAGE
C
SarA-TurboID A total protein
SarA-TurboID B total protein
SarA-TurboID A beads
SarA-TurboID B beads
SarA-TurboID A supernatant
SarA-TurboID B supernatant
kDa
180
130
100
70
55
40
35
25
15
SA-HRP


**Fig. S2.**

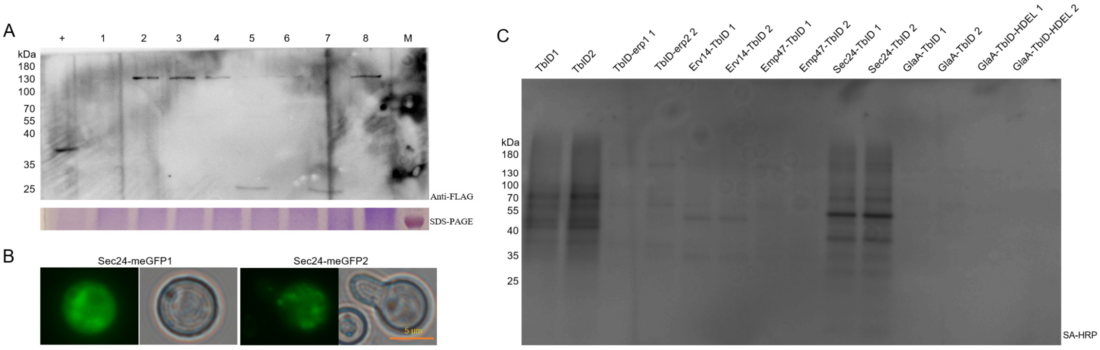

A
+ 1 2 3 4 5 6 7 8 M
kDa
180
130
100
70
55
40
35
25
Anti-FLAG
SDS-PAGE
B
Sec24-meGFP1
Sec24-meGFP2
5 μm
C
TbID1
TbID2
TbID-erp1 1
TbID-erp2 2
Erv14-TbID 1
Erv14-TbID 2
Emp47-TbID 1
Emp47-TbID 2
Sec24-TbID 1
Sec24-TbID 2
GlaA-TbID 1
GlaA-TbID 2
GlaA-TbID-HDEL 1
GlaA-TbID-HDEL 2
kDa
180
130
100
70
55
40
35
25
SA-HRP


**Fig. S3.**

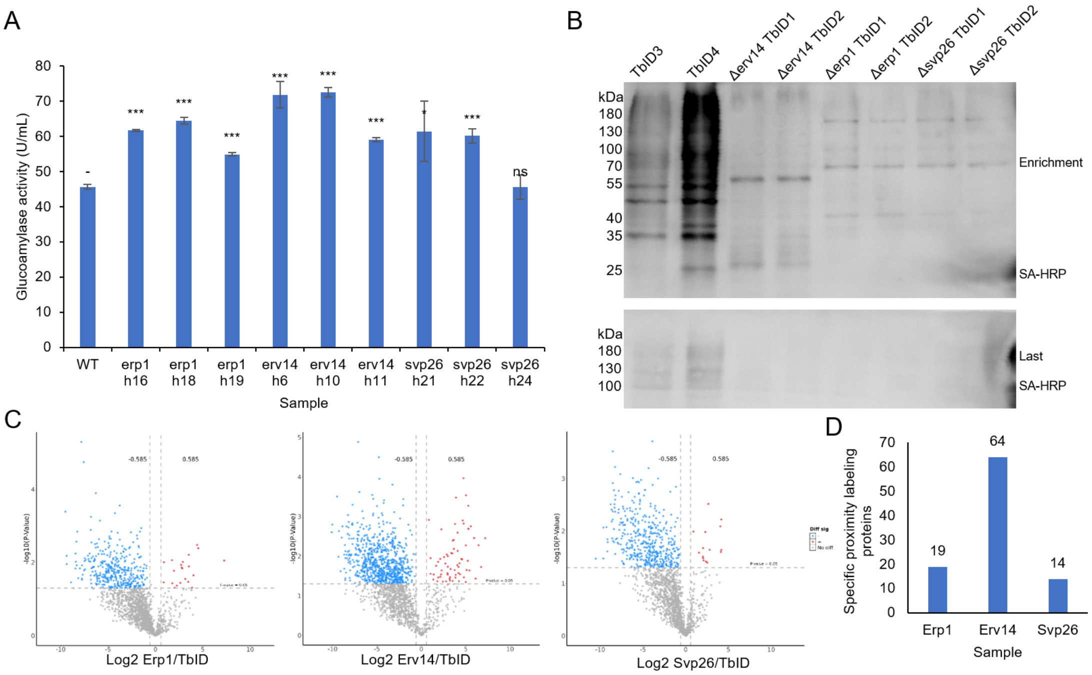

A
Glucoamylase activity (U/mL)
80
70
60
50
40
30
20
10
0
- *** *** *** *** *** *** * *** ns
WT
erp1 h16
erp1 h18
erp1 h19
erv14 h6
erv14 h10
erv14 h11
svp26 h21
svp26 h22
svp26 h24
Sample
B
TbID3
TbID4
Δerv14 TbID1
Δerv14 TbID2
Δerp1 TbID1
Δerp1 TbID2
Δsvp26 TbID1
Δsvp26 TbID2
kDa
180
130
100
70
55
40
35
25
Enrichment
SA-HRP
kDa
180
130
100
Last
SA-HRP
C
-log10(P-Value)
4
2
0
-0.585
0.585
P-value = 0.05
-10 -5 0 5 10
Log2 Erp1/TbID
-log10(P-Value)
5
4
3
2
1
0
-0.585
0.585
P-value = 0.05
-10 -5 0 5 10
Log2 Erv14/TbID
-log10(P-Value)
3
2
1
0
-0.585
0.585
P-value = 0.05
-10 -5 0 5 10
Log2 Svp26/TbID
Diff sig
-
+
No diff
D
Specific proximity labeling proteins
70
60
50
40
30
20
10
0
19
64
14
Erp1
Erv14
Svp26
Sample


**Fig. S4.**

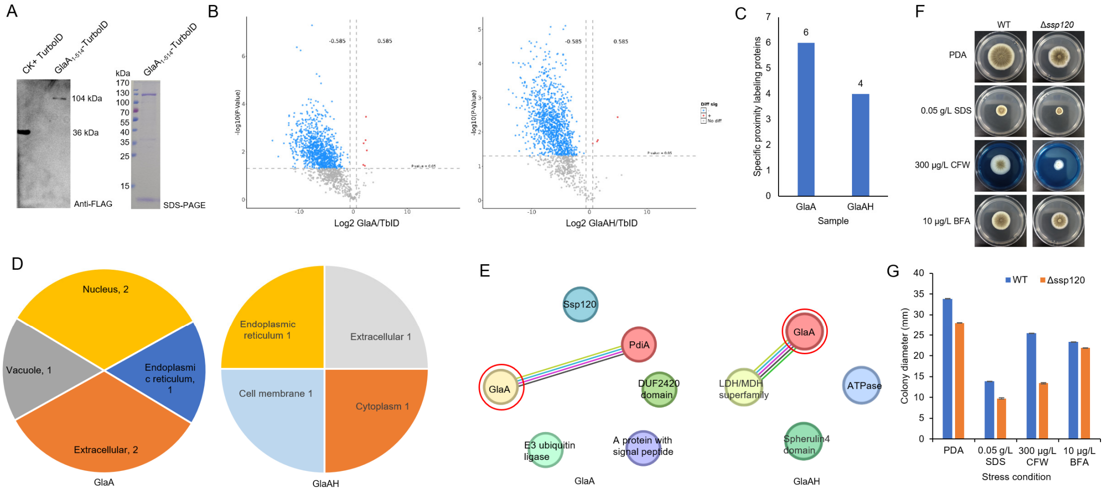

A
CK+ TurboID
$GlaA_{1-514}$-TurboID
104 kDa
36 kDa
Anti-FLAG
kDa
170
130
100
70
55
40
35
25
15
$GlaA_{1-514}$-TurboID
SDS-PAGE
B
-log10(P-Value)
6
4
2
0
-0.585
0.585
P-value = 0.05
-10
0
10
Log2 GlaA/TbID
-log10(P-Value)
5
4
3
2
1
0
-0.585
0.585
P-value = 0.05
-10
0
10
Log2 GlaAH/TbID
Diff sig
-
+
No diff
C
Specific proximity labeling proteins
7
6
5
4
3
2
1
0
6
4
GlaA
GlaAH
Sample
D
Nucleus, 2
Endoplasmic reticulum, 1
Extracellular, 2
Vacuole, 1
GlaA
Endoplasmic reticulum 1
Extracellular 1
Cell membrane 1
Cytoplasm 1
GlaAH
E
Ssp120
PdiA
GlaA
DUF2420 domain
E3 ubiquitin ligase
A protein with signal peptide
GlaA
GlaA
LDH/MDH superfamily
ATPase
Spherulin4 domain
GlaAH
F
WT
Δ*ssp120*
PDA
0.05 g/L SDS
300 μg/L CFW
10 μg/L BFA
G
Colony diameter (mm)
40
35
30
25
20
15
10
5
0
WT
Δssp120
PDA
0.05 g/L SDS
300 μg/L CFW
10 μg/L BFA
Stress condition


**Fig. S5.**

**Table S1 Strains used in this study.**

| Strains | Characteristics | Source |
| --- | --- | --- |
| *E. coli* Mach1 T1 | Clone plasmid strain | This lab |
| *A. niger* CBS513.88 Δ*kusA* | control strain (WT) | This lab |
| *A. niger* CBS-CT | Δ*kusA*Δ*pyrG* | This lab |
| *A. niger* CBS513.88 Δ*erp1* | Δ*erp1* | (Zheng et al., 2023) |
| *A. niger* CBS513.88 Δ*erp2* | Δ*erp2* | (Zheng et al., 2023) |
| *A. niger* CBS513.88 Δ*erv14* | Δ*erv14* | (Zheng et al., 2023) |
| *A. niger* CBS513.88 Δ*erv25* | Δ*erv2* | (Zheng et al., 2023) |
| *A. niger* CBS513.88 Δ*svp26* | Δ*svp26* | (Zheng et al., 2023) |
| *A. niger* CBS513.88 Δ*emp24* | Δ*emp24* | (Zheng et al., 2023) |
| *A. niger* CBS513.88 Δ*erv29* | Δ*erv29* | (Zheng et al., 2023) |
| *A. niger* CBS513.88 Δ*vip36* | Δ*vip36* | (Zheng et al., 2023) |
| *A. niger* CBS513.88 Δ*vip36* | Δ*vip36* | (Zheng et al., 2023) |
| *A. niger* CBS513.88 Δ*emp47* | Δ*emp47* | (Zheng et al., 2023) |
| *A. niger* CBS513.88 Δ*kusA* p17 | Mid::P*tef-glaA-megfp-ptrA* | This study |
| *A. niger* CBS513.88 Δ*erp1* p17 | Δ*erp1* Mid::P*tef-glaA-megfp-ptrA* | This study |
| *A. niger* CBS513.88 Δ*erp2* p17 | Δ*erp2* Mid::P*tef-glaA-megfp-ptrA* | This study |
| *A. niger* CBS513.88 Δ*erv14* p17 | Δ*erv14* Mid::P*tef-glaA-megfp-ptrA* | This study |

| | | |
|---|---|---|
| *A. niger* CBS513.88 Δ*erv25* p17 | Δ*erv25* Mid::P*tef-glaA-megfp-ptrA* | This study |
| *A. niger* CBS513.88 Δ*svp26* p17 | Δ*svp26* Mid::P*tef-glaA-megfp-ptrA* | This study |
| *A. niger* CBS513.88 Δ*emp24* p17 | Δ*emp24* Mid::P*tef-glaA-megfp-ptrA* | This study |
| *A. niger* CBS513.88 Δ*erv29* p17 | Δ*erv29* Mid::P*tef-glaA-megfp-ptrA* | This study |
| *A. niger* CBS513.88 Δ*vip36* p17 | Δ*vip36* Mid::P*tef-glaA-megfp-ptrA* | This study |
| *A. niger* CBS513.88 Δ*emp47* p17 | Δ*emp47* Mid::P*tef-glaA-megfp-ptrA* | This study |
| *A. niger* CBS513.88 *attB* | Δ*kusA*Δ*pyrG Mid::Int810-attB* | (Yao et al., 2025) |
| *A. niger* CBS513.88 39v22 | *midAn17g00740*::P*tef*-virD2*NLS-dCas9-NLS-MXI1-hph* | This study |
| *A. niger* CBS513.88 39av13 | *attP&attB*::P*tef*-virD2*NLS-dCas9-NLS-MXI1-hph* | This study |
| *A. niger* CBS513.88 sgRNA-*sarA* 2 | *attP&attB*::P*tef*-virD2*NLS-dCas9-NLS-MXI1-hph pyrG::PU6-sgRNAsarA-pyrG* | This study |
| *A. niger* CBS513.88 sgRNA-*sarA* 4 | *attP&attB*::P*tef*-virD2*NLS-dCas9-NLS-MXI1-hph pyrG::PU6-sgRNAsarA-pyrG* | This study |
| *A. niger* CBS513.88 sgRNA-*sarA* 7 | *attP&attB*::P*tef*-virD2*NLS-dCas9-NLS-MXI1-hph pyrG::PU6-sgRNAsarA-pyrG* | This study |
| *A. niger* CBS513.88 sgRNA-*sec12* 17 | *attP&attB*::P*tef*-virD2*NLS-dCas9-NLS-MXI1-hph pyrG::PU6-sgRNAsec12-pyrG* | This study |
| *A. niger* CBS513.88 sgRNA-*sec12* 19 | *attP&attB*::P*tef*-virD2*NLS-dCas9-NLS-MXI1-hph pyrG::PU6-sgRNAsec12-pyrG* | This study |
| *A. niger* CBS513.88 sgRNA-*sec24* 10 | *attP&attB*::P*tef*-virD2*NLS-dCas9-NLS-MXI1-hph pyrG::PU6-* | This study |

| | | |
|---|---|---|
| | *sgRNAsec24-pyrG* | |
| *A. niger* CBS513.88 sgRNA-*sec24* 12 | *attP&attB*::P*tef*-virD2*NLS-dCas9-NLS-MXI1-hph pyrG::PU6-sgRNAsec24-pyrG* | This study |
| *A. niger* CBS513.88 10 | *amyA*::P*amyA-TurboID*-3×*FLAG-pyrG* | This study |
| *A. niger* CBS513.88 *sec24-megfp* | *pyrG*::P*tef-sec24-megfp-pyrG* | This study |
| *A. niger* CBS513.88 25pt | *pyrG*::P*tef-sec24-TurboID-pyrG* | This study |
| *A. niger* CBS513.88 31h | Δ*erv14 pyrG::*P*tef-erv14-TurboID-hph* | This study |
| *A. niger* CBS513.88 38h | ΔA*erp1 pyrG::*P*tef-erp1*Sig-*TurboID-erp1-hph* | This study |
| *A. niger* CBS513.88 40h | Δ*svp26 pyrG::*P*tef-svp26-TurboID-hph* | This study |
| *A. niger* CBS513.88 Δ*ssp120* | Δ*ssp120* | This study |
| *A. niger* CBS513.88 p20p | *pyrG*::P*tef*-s*arA-TurboID-pyrG* | This study |
| *A. niger* CBS513.88 p20a | pFC330-*Ptef*-s*arA-TurboID-pyrG* | This study |
| *A. niger* CBS513.88 *megfp* | pFC330-P*tef-megfp* | This study |
| *A. niger* CBS513.88 p11 | *amyA*::P*amyA-glaA*sig-*megfp-pyrG* | This study |
| *A. niger* CBS513.88 p23er | *pyrG*::Ptef-*glaA*$_{1-514}$-*megfp-HDEL-pyrG* | This study |
| *A. niger* CBS513.88 p23a | pFC330-P*tef-glaA*$_{1-514}$-*TurboID-pyrG* | This study |
| *A. niger* CBS513.88 p23eT | *pyrG*::P*tef-glaA*$_{1-514}$-*TurboID-HDEL-pyrG* | This study |

**Table S2 sgRNA spacer sequences used for gene suppression.**

| Gene Name (Gene ID) | sgRNA Sequence (5’→ 3’) |
| --- | --- |
| TSS *sarA*（An01g04040） | GCTGGGCTGGAGATAAGAGC |
| TSS *sec12*（N/A） | GGAGGGAGAGAGGAAGCAGA |
| TSS *sec24*（An08g10650） | GGAAAGGCGACGATGAACGA |

**Table S3 Plasmids used in this study.**

| Plasmids | Characteristics | Source |
| --- | --- | --- |
| p10 | TurboID expression | This study |
| 330-*megfp* | meGFP expression | This study |
| p11 | GlaA signal peptide-meGFP expression | This study |
| p17 | GlaA-meGFP expression | This study |
| p20p | SarA-TurboID expression | This study |
| p20a | SarA-TurboID expression | This study |
| p23er | $GlaA_{1-514}$-meGFP-HDEL expression | This study |
| p23a | $GlaA_{1-514}$-TurboID expression | This study |
| p23eT | $GlaA_{1-514}$-TurboID-HDEL expression | This study |
| *sec24-megfp* | Sec24-meGFP expression | This study |
| p25pt | Sec24-TurboID expression | This study |
| p31h | Erv14-TurboID expression | This study |
| p38h | Erp1 signal peptide-TurboID-Erp1 expression | This study |
| p40h | Svp26-TurboID expression | This study |
| p39v | dCas9-Mxi1 expression | This study |
| p39av | dCas9-Mxi1 expression | This study |
| sgRNA-*sec12* | *sec12* sgRNA expression | This study |
| sgRNA-*sarA* | *sarA* sgRNA expression | This study |
| sgRNA-*sec24* | *sec24* sgRNA expression | This study |

**Table S4 The primers for cloning works used in this study.**

| Primer Name | Prime Sequence 5’→3’ |
| --- | --- |
| 10-1TPI5'UTR_TurboID-F | TATACACAACTGGGCCCATGAAGGATAATACTGTGCCTC |
| 10-1FLAG_TurboID-R | TCGTCGTCATCCTTGTAATCCTTCTCGGCGGATCGCAG |
| FLAG-F | GATTACAAGGATGACGACGATA |
| 10-2pyrG_TglaA-R | CGCGTTCTCGAGGAAGTTGCTTAATTAAGCGTTGGACTGGAGCTGCA |
| 17-1glaA-Primer-F | ATGTCGTTCCGATCTCTACTC |
| 17-1glaA-sfi-R | CCCGCCAGGTGTCAGTCAC |
| 17-2GA5_megfp-F | ggcgcaggcgccggcgcaggcgccggcgcaATGGTCTCGAAAGGCGAGGA |
| 17-2meGFP_Primer 2-R | TTTGTATAGCTCATCCATGCCG |
| Mid up92-F | ggtcggcactgaattggtgt |
| Mid down108-R | gttgtccagtaggttggcgg |
| 20a-Ptef_sarA-F | AACATAACACAACCTTCACCATGTGGCTCATTAACTGGTTCT |
| 20-2link_sarAcD-R | CCTGCGCCGGCGCCTGCGCCGACGTATTGAGACAGCCATCTG |
| 19-3link_TurboID-F | GGCGCAGGCGCCGGCGCAGGCGCCGGCGCAATGAAGGATAATACTGTGCCTCTTAAACT |
| 19a_Ptefs-R | CCAGGTCATGTAATATCACGTGATAAGCAAGGTACACGCA |
| 25-1Ptef_sec24-F | aacataacacaaccttcaccATGGCAGCACCACAAGGG |
| 25-1link\|sec24-R | cctgcgccggcgcctgcgccCTGAACAACCTTTTCCCGCAG |
| 25p-2GA5\|megfp-F | ggcgcaggcgccggcgcaggcgccggcgcaatgGTCTCGAAAGGCGAGGA |
| pz1-2Ttef\|megfp-R | ggcataaatcgaatgtccgctcaTTTGTATAGCTCATCCATGCCG |

| | |
| --- | --- |
| 23-2\|Ptef-R | ggtgaaggttgtgttatgttttgtg |
| 31-1Ptef\|erv14-F | aacataacacaaccttcaccATGTCCGGTGAAGCCTGG |
| 31-1link\|erv14-R | cctgcgccggcgcctgcgccGTGAGACTCGTCGCGGATC |
| 38c-4Strep\|3xFLAG-R | TTACTTCTCGAACTGGGGGTGGCTCCAtttatcgtcatcatctttgtagtcc |
| 38c-1flagStrep\|Ttef-F | GCCACCCCCAGTTCGAGAAGTAAgcggacattcgatttatgccg |
| 38-2Ptef\|erp1Sig-F | aacataacacaaccttcaccATGGCTCCGGTCAGATCCTC |
| 38-2FlagStrep\|Sig-2R | cgtcgtcatccttgtaatcCTTCTCGAACTGGGGGTGGCTCCAGGCGTTGGCGGGCACC |
| 38-3TurboID\|3xFlag-R | GGCACAGTATTATCCTTCATtttatcgtcatcatctttgtagtcc |
| 38-4TurboID-F | ATGAAGGATAATACTGTGCCTCTT |
| 38-4 link\|TurboID-R | tgcgccggcgcctgcgccggcgcctgcgccCTTCTCGGCGGATCGCAG |
| 38-5link\|erp1f-F | ccggcgcaggcgccggcgcaCTCTACTTCTACATGGACGGCC |
| 38-5Ttef\|erp1f-R | ggcataaatcgaatgtccgcTtATGTCAACTTCTGCTTGATGAAG |
| 32n-1\|Ttef-F | TAAgcggacattcgatttatgccg |
| 39a-1_18TattP-Ptef-F | ATGCCTGCAGGTCGACGATGTGGTTTGTCTGGTCAACCACCGCGGTCTCAGTGGTGTACGGTACAAACCCAcgagacagcagaatcaccg |
| 39v-0 virD2_Ptef-R | TCATCATTTCTGCGTTTCATggtgaaggttgtgttatgttttgt |
| 39v-1Ptef_dCas9-F | ATGAAACGCAGAAATGATGAGGAAGCTGGACCCTCTGGGGCGAACCGTAAGGGCCTCAAGGGGCCCatggacaagaag |
| 39-1Flag_Mix1-R | atcgtcatcatctttgtagtccttgtcatcatcgtccttatagtccttatcgtcgtcatccttgtaatcgcctctgggagagggcat |
| 0n-0Flagstrep_Ttef-R | actacaaagatgatgacgataaaTGGAGCCACCCCCAGTTCGAGAAGTAAAGATCTgcggacattcgatttatg |

| | |
| --- | --- |
| 40h-1Ptef_svp26-F | aaaacataacacaaccttcaccATGTGGATCCTACCCTTGGTAG |
| 40h-1link\|svp26-R | cctgcgccggcgcctgcgccGAAGCCTTTTGCCCGTTCAC |
| 9amyA_uu94F | CGCTCCATCTAAATGTTCTGGC |
| 9amyA_dd144R | GCATCCTGTGTTATCTTCGCCC |
| q_gpdA-F | GCATCCTCGGCTACACTGAG |
| q_gpdA-R | TGGGCATCAACCTTGGAGAT |
| q_sarA-F | tacgatctcctggcctccctt |
| q_sarA-R | cccaggtcgaaggtcgtgaa |
| q_sec12(atg)-F | ATGTCTCCCTCCATTCCCTCG |
| q_sec12-R | GACGACTTCGGAGATCTCGG |
| q_sec24-F | tccttacccagcccttcaat |
| q_sec24-R | aacttgtggtcgggacgg |
| 19h-2\|hph-F | GCTAGTGGAGGTCAACACAT |
| q_TurboID-R | GCCTGTTATGCCTGCGAGT |
| pyrG_706-F | GCCTAGGCCCCTATATCGCA |
| OE-UP-F | CGCTCCTCACAATGGAATCTTT |
| OE-DN-F | TCTTTACGACTGGGGTGAATCT |
| OE-DN-R | GGAAGGAAGGGAGAGATTGTTA |

#### Table S5 Enrichment conditions for StrepII-tagged protein Sec24-TurboID fusion protein.

| Channel | Weight (g) | Enrichment time (min) | Digitonin (%) | Number of washes |
|---|---|---|---|---|
| 1 | 0.05 | 0 | 0.1 | 3 |
| 2 | 0.05 | 10 | 0.1 | 3 |
| 3 | 0.05 | 30 | 0.1 | 3 |
| 4 | 0.05 | 120 | 0.1 | 3 |
| 5 | 0.05 | 120 | 0.1 | 1 |
| 6 | 0.05 | 120 | 0.5 | 3 |
| 7 | 0.2 | 120 | 0.1 | 3 |
| 8 | 0.1 | 120 | 0.1 | 3 |
